# Gut Microbial Phospholipids Associate with Protection from Airway Atopic Disease and Induce Antiviral Immunity in Urban Children

**DOI:** 10.64898/2026.12.22.775907

**Authors:** Mustafa Özçam, Din L. Lin, Kathryn E. McCauley, Dirk Tolson, Claire S. Schachtschneider, Shivani Mandalaparthi, Mark Devries, Punit Sundaramurthy, Cynthia M. Visness, Agustin Calatroni, Lisa M. Wheatley, Carolyn H. Baloh, Srinath Sanda, Stacie M. Jones, Patrice M. Becker, Katherine Rivera-Spoljaric, Meyer Kattan, George T. O’Connor, Robert A. Wood, Leonard B. Bacharier, Alkis Togias, Daniel J. Jackson, Matthew C. Altman, James E. Gern, Susan V. Lynch

**Affiliations:** Department of Medicine, University of California, San Francisco, CA, USA; Center for Advanced Microbiome Research and Innovation, Institute for Genome Sciences, University of Maryland School of Medicine, Baltimore, MD, USA; Department of Microbiology and Immunology, University of Maryland School of Medicine, Baltimore, MD, USA; Department of Pediatrics, University of Wisconsin-Madison, Madison, WI, USA; Rho Inc., Durham, NC, USA; National Institute of Allergy and Infectious Diseases, National Institutes of Health, Bethesda, MD, USA; The Immune Tolerance Network, Boston, MA, USA; Division of Allergy and Clinical Immunology, Brigham and Women’s Hospital, Boston, MA, USA; Harvard Medical School, Boston, MA, USA; The Immune Tolerance Network, San Francisco, CA, USA; Division of Allergy and Immunology, Department of Pediatrics, University of Arkansas for Medical Sciences and Arkansas Children’s Hospital, Little Rock, AR, USA; Washington University in St Louis, St Louis, MO, USA; Columbia University Medical Center, New York, NY, USA; Pulmonary Center, Boston University School of Medicine, Boston, MA, USA; Departments of Pediatrics and Allergy and Immunology, Johns Hopkins University, Baltimore, MD, USA; Department of Pediatrics, Vanderbilt University Medical Center, Nashville, TN, USA; Department of Medicine, University of Washington, Seattle, WA, USA

**Keywords:** Atopy, asthma, wheezing, lung function, microbiome, phospholipids

## Abstract

Emerging evidence links infant gut microbiome perturbations and lipid dysfunction with childhood atopy and asthma development, yet gut microbiome features associated with airway protection in older children remain poorly characterized. To assess these relationships, we performed a cross-sectional gut microbiome and paired nasal epithelial transcriptomic study of 9-10 year-old children in an urban, predominantly low socioeconomic multicenter cohort (N=345) with previously defined respiratory endotypes. Fecal microbial phospholipids associated with low-atopy-associated respiratory endotypes with both phosphatidylcholines and lysophospholipids positively correlated with lung function and negatively associated with mucus secretion. Fecal phosphatidylethanolamines were positively correlated with nasal epithelial antiviral immunity. *Ex vivo* exposure of primary human bronchial epithelial cells to 1-palmitoyl-2-oleoyl-sn-glycero-3-phosphoethanolamine upregulated a program of type-I interferon-stimulated antiviral effector pathways and suppressed type 2 inflammatory genes, even upon rhinovirus C15 infection. These findings indicate that microbial cell wall phospholipids may promote airway antiviral immunity while suppressing allergic inflammation.

## Introduction

The prevalence of childhood atopic diseases (atopic dermatitis, allergic rhinitis, and food allergy) and asthma have increased considerably over the past several decades and disproportionately impacts US urban children living below the federal poverty threshold^1,2^. In these high-risk populations, food insecurity and limited access to fresh, unprocessed foods are common^3^ exposures that have been linked with perturbed gut microbiomes and asthma development^4^. A growing body of evidence indicates that functionally depleted and metabolically perturbed infant gut microbiomes associate with subsequent development of childhood atopic conditions and asthma^5–11^. In particular, gut microbial lipid metabolites, including short chain fatty acids^4,12–14^, linoleic acid metabolic products^15,16^ and bacterial cell membrane phospholipids^17^ have been shown to modulate immunity, including airway mucosal immune responses. However, whether similar relationships exist in older children and the metabolites and mechanisms by which the gut microbiome impacts airway mucosal immunity and respiratory health in later childhood remain poorly understood.

The Urban Environment and Childhood Asthma (URECA) birth cohort, a prospective observational study of children from neighborhoods in Baltimore, Boston, New York City, and St. Louis with high rates of poverty, was designed to investigate the risk factors associated with childhood atopy and asthma development. Expectant families whose children were at high risk for developing atopy and asthma due to a maternal or paternal history of atopic diseases (asthma, allergic rhinitis, or eczema) were recruited prenatally from neighborhoods where at least 20% of the population lives below the poverty line^18,19^. Previously, latent class mixed models, a statistical approach used to identify hidden (latent) subgroups within a population based on longitudinal data, were applied to longitudinal wheeze, atopy, and lung function data collected from URECA children over the first 10 years of life. This approach identified six distinct respiratory endotypes; low wheeze/low atopy (**LW-LA**), transient wheeze/low atopy (**TW-LA**), high wheeze/low atopy (**HW-LA**), low wheeze/high atopy (**LW-HA**), moderate wheeze/high atopy (**MW-HA**), and high wheeze/high atopy/low lung function (**HW-HA-LF**), and four distinct atopy (low, medium, high, low-late increase) and wheezing (transient decrease, low, medium and high) trajectories^20,21^. We hypothesized that the gut microbial functional capacity and metabolites associate with airway epithelial immune responses and atopic respiratory endotypes in urban children. To test this, we sought to initially identify gut microbiome functional features and metabolic products associated with these respiratory endotypes in school-age urban children. We additionally aimed to uncover mechanisms by which specific gut microbial metabolites may shape airway transcriptional responses, particularly T2 and antiviral responses which are dysregulated in those with atopic asthma^22–24^.

We employed an integrated multi-omics approach leveraging 16S rRNA sequencing (n=345), shotgun metagenomics (n=155), untargeted metabolomics (n=157), and airway transcriptomes (n=118) to examine how gut microbiome functional capacity relates to respiratory endotypes and airway immune responses in URECA children. Children with high atopy-associated respiratory endotypes harbored gut microbiomes enriched for pathways producing medium- and long-chain fatty acids which have previously been implicated in inflammatory processes^25^. Conversely, children with low atopy respiratory endotypes exhibited fecal microbiomes enriched for bacterial cell membrane phospholipid biosynthesis pathways and their phospholipid products, including 1-palmitoyl-2-oleoyl-sn-glycero-3-GPE which was positively correlated with lung function and airway antiviral immune gene expression. These findings were confirmed in an independent cohort of peanut allergic children undergoing peanut oral immunotherapy (POIT); identical fecal bacterial lysophospholipids were associated with peanut allergy remission in this trial population. Finally, *ex vivo* exposure of primary human bronchial epithelial cells to 1-palmitoyl-2-oleoyl-sn-glycero-3-GPE suppressed T2 inflammatory genes while upregulating type I interferon-stimulated antiviral effector genes, indicating that this gut microbial phospholipid can program atopy protective airway responses.

## Results

### Fecal microbiota composition relates with respiratory endotypes

To determine whether fecal microbiota composition at 9 years of age is associated with respiratory endotypes, atopy, and wheezing trajectories in children enrolled in the URECA cohort, 16S rRNA sequencing data were generated for 345 participants with previously defined respiratory endotypes, atopy, and wheezing trajectories, which were determined based on longitudinal patterns of wheeze, aeroallergen sensitization, and lung function through age^6^ (**Figure 1A**) (see Method Section). These endotypes include three low atopy (**LA**)-associated respiratory endotypes (LW-LA, TW-LA, HW-LA), and three high atopy (**HA**)-associated respiratory endotypes (LW-HA, MW-HA, HW-HA-LF). Demographic and clinical data were similar for children in the analysis dataset to those in the overall cohort (**Table S1**)^6^.

**Figure 1.**
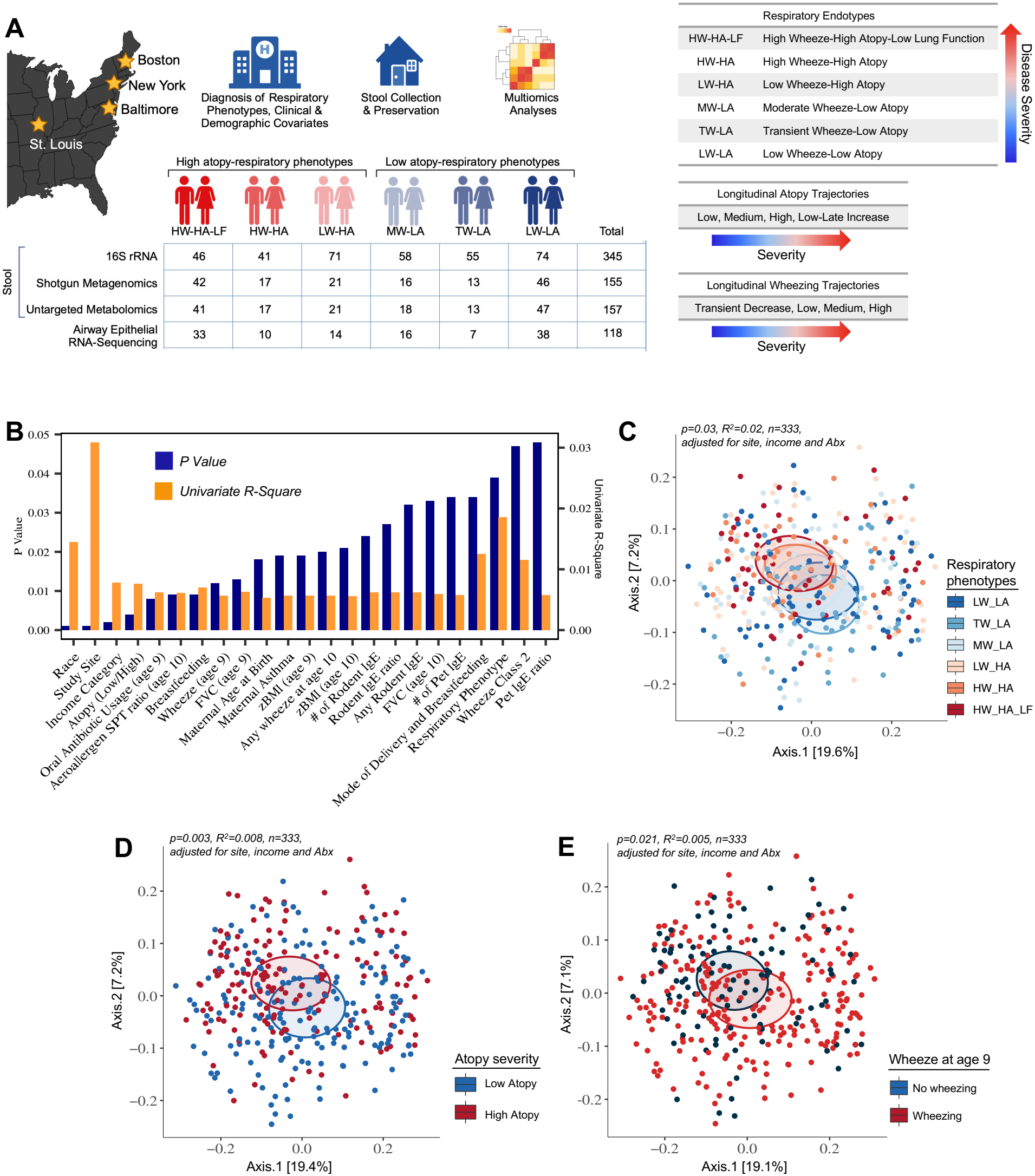
Gut microbiome composition is associated with distinct respiratory endotypes. **a,** Study overview including study sites, sample sizes, data collection and analyses. The total sample size in this figure only shows participants with a determined longitudinal respiratory endotype. **b,** Clinical and demographic variables significantly associated with gut microbiome composition based on *PERMANOVA* analyses with unweighted Unifrac distance metrics adjusted for study site, antibiotic (Abx) usage and income category. Blue and orange bars represent *p* and *R*^2^ values, respectively. **c,** Ordination of gut microbiome composition between six different respiratory endotypes, **d,** LA versus HA-associated respiratory endotypes, and **e,** presence versus absence of reported wheezing.

Fecal microbiota composition associated with respiratory endotypes (*p=0.039, R*^2^*=0.019*), respiratory atopy endotype (HA versus LA status; *p=0.004, R*^2^*=0.008*), longitudinal wheezing trajectory (*p=0.047, R*^2^*=0.012*), wheeze at age nine years (*p=0.012, R*^2^*=0.006*) and ten years (*p=0.02, R*^2^*=0.006*), maternal asthma status (*p= 0.019, R*^2^*=0. 006*) and forced vital capacity (FVC) at 9 years (*p=0.013, R*^2^*=0.006*). Race and ethnicity, study site, oral antibiotic usage at age nine, and income category were also associated with the variance in gut microbiota composition (**Figure 1B & Table S2**). Therefore, all relevant subsequent 16S rRNA statistical analyses were adjusted for study site, oral antibiotic usage at age nine, and income category since race and study site were colinear with income. Interestingly, breastfeeding in the first year of life was associated with the fecal microbiota composition at 9-years of age (*p=0.009, R*^2^*=0.007*), suggesting that early life mode of nutrition exerts a long-term influence on fecal microbiota composition.

In analyses adjusted for covariates (study site, oral antibiotic usage, and income category), the fecal microbiota β-diversity, which represents the inter–personal (i.e. between sample) taxonomic composition, significantly differed across children with distinct respiratory endotypes (*PERMANOVA, p=0.03 R*^2^*=0.02,* **Figure 1C**), and the fecal microbiota composition of children with LA-associated respiratory endotypes (LW-LA, TW-LA, and HW-LA) was significantly different from that of children with HA-associated respiratory endotypes (LW-HA, MW-HA, and HW-HA-LF; *PERMANOVA, p=0.003, R*^2^*=0.008*, **Figure 1D**). Microbiota diversity (Shannon’s index) was significantly lower in children with HW-HA respiratory endotypes compared with children with LW-LA respiratory endotypes (*p=0.03*, Wilcoxon signed-rank test**. Figure S1A**). Finally, the fecal microbiota of children with wheezing was significantly different from that of participants with no wheezing at 9 years of age (*PERMANOVA, p=0.021, R*^2^*=0.005*, **Figure 1E**).

Next, using generalized linear mixed-models, we identified the differentially abundant taxa (sequence variants [SVs]) between LA versus HA-associated respiratory endotypes. The mean relative abundance of *Bacteroides caccae* (**Figure S1B**) and *Lachnospiraceae ssp.* (**Figure S1C**) are increased in children with HA-associated respiratory endotypes (*p.fdr=0.04 for both*, generalized linear mixed models **Table S3**). Additionally, children with no wheezing had a higher abundance of *Alistipes finegoldii/onderdonkii (p.fdr=0.009,* **Figure S1D***), Enterobacteriaceae ssp. (p.fdr=0.01,* **Figure S1E**), and another *Lachnospiraceae ssp. (p.fdr=0.02,* **Figure S1F**) compared to children without wheezing at nine years of age (generalized linear mixed models. **Table S4**). Taken together, our data suggest that fecal microbiota composition is associated with severity of atopy, wheezing and distinct respiratory endotypes in economically disadvantaged school-age children living in urban environments.

### Perturbation in gut microbial lipid biosynthesis capacity associate with high atopy

Next, to investigate the relationship between fecal microbiome functional capacity and atopy/wheezing severity, we performed shotgun metagenomic sequencing on a subset of fecal samples (n=155), focusing primarily on children with HW-HA-LF and LW-LA respiratory endotypes. The sample sizes for each endotype are listed in **Figure 1A**, representing 80 high-atopic and 75 low-atopic respiratory phenotypes, all of which were used in the subsequent analyses.

Fecal microbiome composition was significantly different between children with LA versus HA-associated respiratory endotypes (*PERMANOVA Euclidian distance matrix, p=0.012, R*^2^*=0.01, n=155*, **Figure 2A**). Fecal microbiomes of children with LA were enriched in microbial pathways associated with microbial growth, including cell wall biosynthesis pathways; peptidoglycan biosynthesis I and III. In contrast, 11 of the 15 pathways significantly enriched in the gut microbiomes of children with HA were related to medium and long-chain fatty acid biosynthetic pathways, including palmitate, stearate, oleate, mycolate, and palmitoleate biosynthetic pathways (*Linear mixed effect model*, *p.fdr<0.05*; **Figure 2B & Table S5**). Thus, shotgun metagenomic sequencing data suggested that the microbial capacity for production of lipids, especially medium- and long-chain fatty acids is increased in children with HA-associated respiratory endotypes, whereas microbial growth and cell-wall biosynthesis pathways are enriched in children with LA-associated respiratory endotypes.

**Figure 2.**
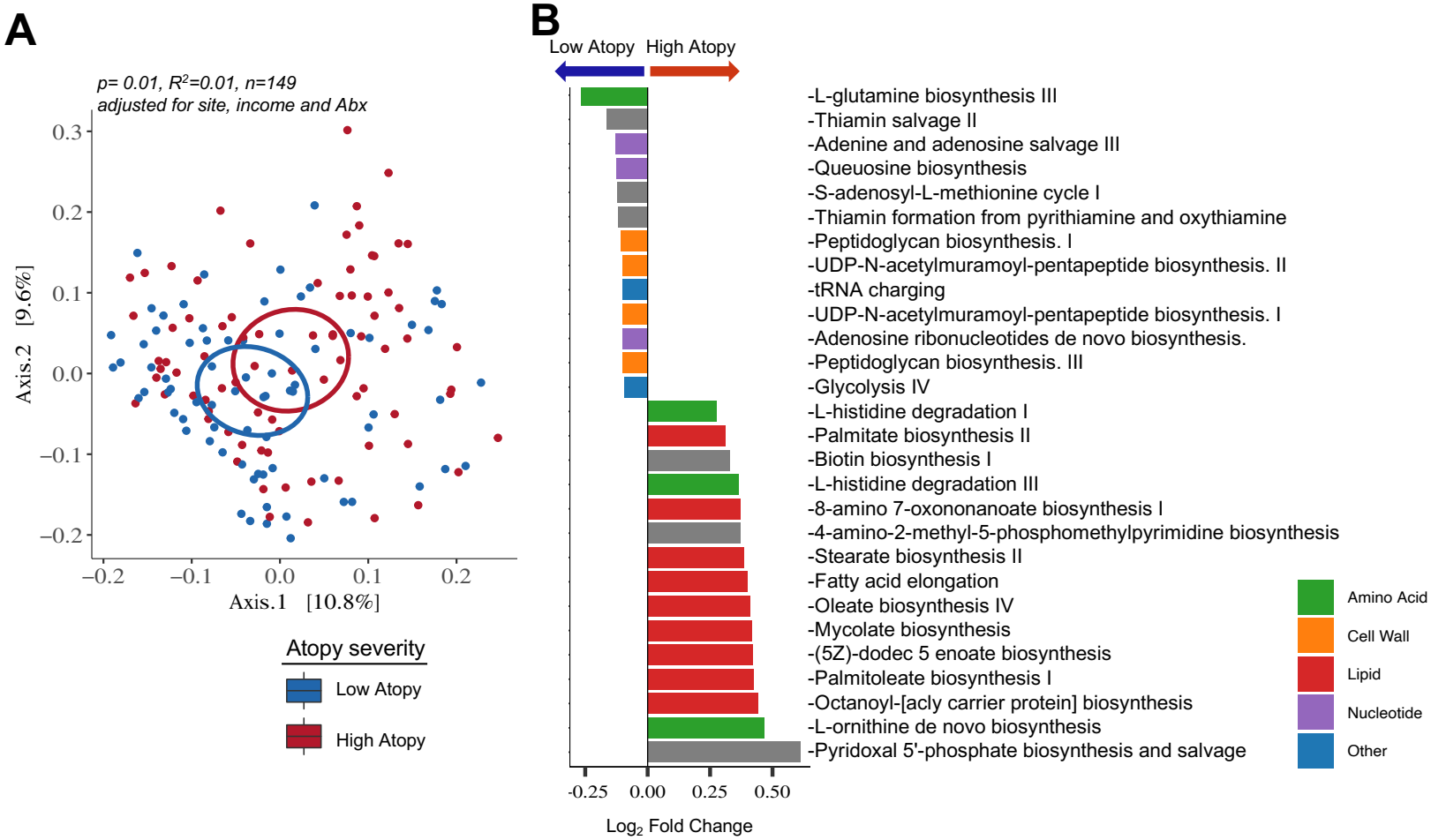
Perturbation in gut microbial lipid biosynthesis capacity associate with high atopy. **a,** Fecal microbial gene pathway composition is distinct between children with LA versus HA-associated respiratory endotypes (*n=155, R*^2^ *= 0.01; P = 0.012*). Six samples with missing data on antibiotics use were not included **b,** Gut microbial pathways enriched in fecal microbiome of children with LA versus HA-associated respiratory endotypes. *Linear mixed effect model p.fdr<0.05* was considered significant. The sample sizes for each endotype were as follows: HW-HA-LF (n=42), HW-HA (n=17), LW-HA (n=21), MW-LA (n=16), TW-LA (n=13), and LW-LA (n=46). Subsequent analyses of lipid biosynthesis pathways included all available samples, while highlighting results from HA (n=80) and LA (n=75) as key comparisons.

### Network analysis identifies lipid metabolite modules associated with atopy and wheezing

Gut microorganisms produce bioactive metabolites that can translocate to distal organs and modulate respiratory immunity and lung function^26–30^. To better understand the functional impact of the differences in gut microbial lipid and cell-wall biosynthesis pathways between children with LA versus HA-associated respiratory endotypes (**Figure 2B**), and to identify gut microbial metabolite biomarkers associated with atopy and wheezing trajectories, untargeted metabolomic analysis was performed on the same 157 fecal samples selected for shotgun metagenomic sequencing (of which 155 yielded high-quality metagenomic data) (**Figure 1A**). We employed weighted gene (metabolite) correlation network analysis (WGCNA) on 1,317 metabolites (**Table S10**) to identify co-associated metabolite networks (modules) that relate to LA versus HA associated respiratory endotypes, and longitudinal atopy and wheezing trajectories (transient decrease, low, medium and high). WGCNA analysis identified 44 Untargeted Metabolite Modules (UMMs; **Table S6**). Relative abundance of seven of these metabolite modules were significantly different between children with LA versus HA-associated respiratory endotypes, and three metabolite modules were significantly different between distinct longitudinal atopy and wheezing trajectories (*p<0.05* considered significant, two-sided *ANOVA,* adjusted for study site, income category, and antibiotic usage at age nine; **Figure 3A, Table S7**). Corroborating the findings from our shotgun metagenomic analysis indicating increased lipid biosynthesis capacity associates with HA-respiratory endotypes, six of the ten atopy and wheezing-associated metabolite modules were comprised primarily of lipid metabolites (**Figure 3A & Figure S2A**). including three modules containing phospholipids (UMM16, UMM24, UMM31).

**Figure 3.**
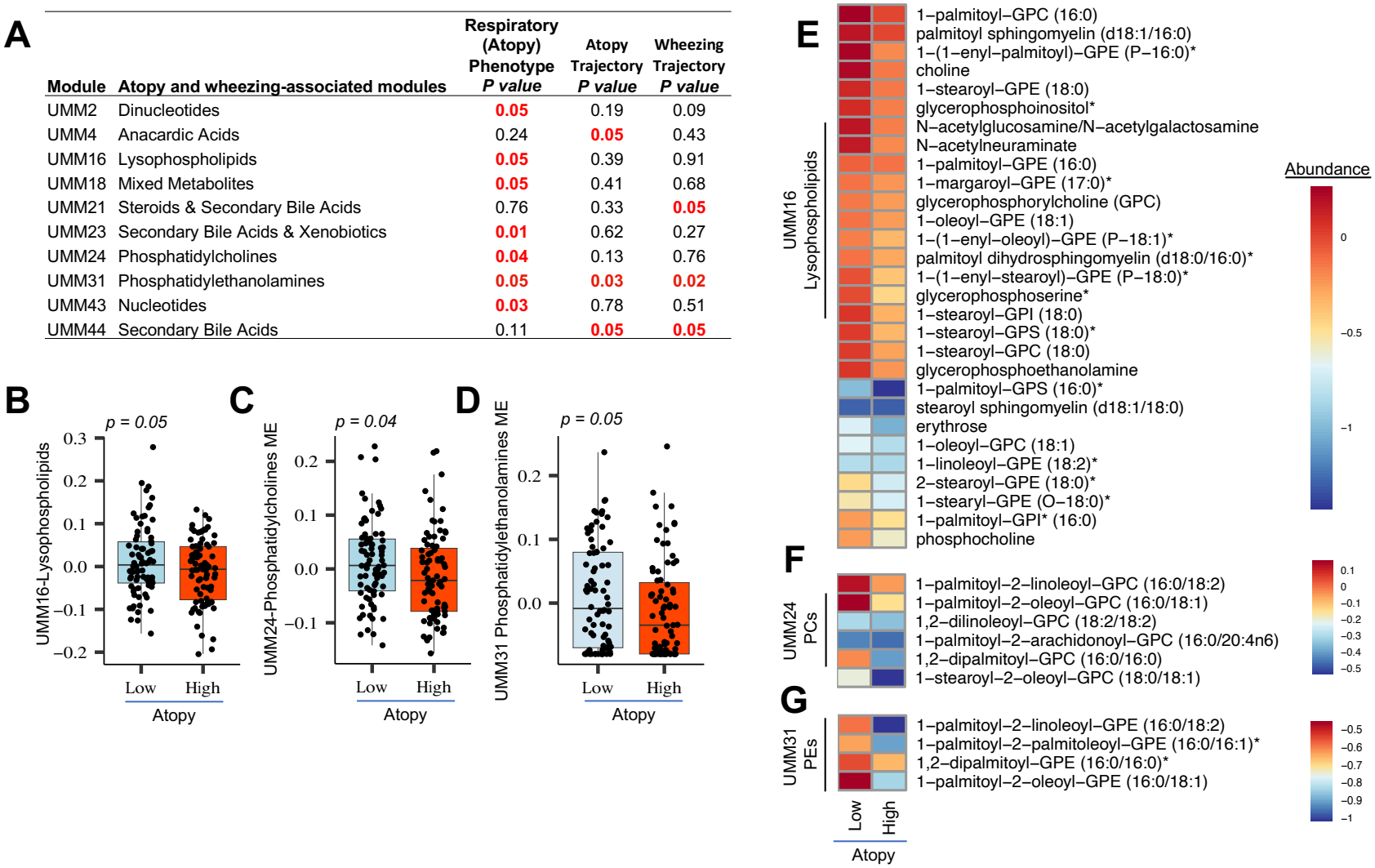
Fecal lysophospholipid, phosphatidylcholine and phosphatidylethanolamine modules are enriched in children with low atopy-associated respiratory endotypes. **a,** Association between untargeted metabolomics module (UMM) eigengenes, representative of the joint abundance profile of a specific module, and atopy and longitudinal wheezing trajectory (*ANOVA*, adjusted for study site, income category and Abx usage at age nine). Significant *p values* (*p<0.05*) are highlighted with red color. **b,** Difference in Module Eigengenes (ME), of UMM16, **c,** UMM24, and **d,** the phospholipid modules between LA versus HA-associated respiratory endotypes (*ANOVA, p<0.05,* adjusted for study site, income category and Abx usage at age nine). Boxplots show the median (center line), 25th and 75th percentiles (box bounds), and whiskers extend to values within 1.5× the interquartile range. n=157 for atopy (LA=78, HA=79). **e,** Abundance of each metabolite of UMM16, **f,** UMM24 and **g,** UMM31 phospholipid modules in the feces of children with LA versus HA-associated respiratory endotypes. Blue colors represent low abundance, and red colors represent a higher abundance.

### Fecal phospholipid modules are enriched in children with low atopy-associated respiratory endotypes

Among the seven metabolite modules associated with respiratory atopy endotypes, the dinucleotides (UMM2), mixed metabolites (UMM18), bile acids and xenobiotics (UMM23), and nucleotide (UMM43) modules were enriched in children with LA-associated respiratory endotypes (**Figure S2A**). Additionally, UMM16, which contains 17 lysophospholipids (**Figures 3B and 3E**), UMM24, which contains six glycerol-phosphatidylcholines (**GPCs**) (**Figures 3C and 3F**), and UMM31, which contains four glycerol-phosphatidylethanolamines (**GPEs**) (**Figures 3D and 3G**), were significantly enriched in children with LA-associated respiratory endotypes (*ANOVA, p<0.05*, adjusted for study site, income category, and antibiotic use at age nine). Notably, the UMM31 phosphatidylethanolamine module was also significantly associated with longitudinal atopy and wheezing trajectories (**Figure 3A**). While BMI did not significantly correlate with the UMM24 or UMM31 phospholipid modules, a modest positive correlation was observed between the UMM16 lysophospholipids module and zBMI at age 9 (r=0.222, p=0.005), suggesting that lysophospholipid levels may partially reflect adiposity-related metabolic changes, and causal inferences specific to this module should be interpreted with appropriate caution. The enrichment of these phospholipid metabolites especially lysophospholipids in children with LA-associated respiratory endotypes suggests a potential protective role for fecal phospholipids in atopic respiratory endotypes.

### Fecal phosphatidylcholines correlate with improved lung function

The phospholipid module (UMM24), containing six phosphatidylcholines (**Figure 3F**), was significantly enriched in children with LA-associated respiratory endotypes (**Figure 3C**). Phospholipids comprise 80% of lung surfactants, of which the majority are phosphatidylcholines^29^. Surfactants reduce surface tension at the air-liquid interface of lung alveoli, thereby preventing atelectasis during breathing and improving lung function^31,32^. To determine if certain phosphatidylcholines in module UMM24 that were increased in the feces of children with LA-associated respiratory endotypes are linked to improved lung function, we identified the key (hub) metabolites (i.e. those metabolites with the highest module membership value) that exhibited the most significant correlation (two-sided *Pearson correlation*) with airway function using forced expiratory volume in the first second (FEV_1_) data collected at 9 years of age (see Method section for details).

1-palmitoyl-2-oleoyl-GPC had the highest module membership and lowest *p* value (**Figure 4A**). Concentration of 1-palmitoyl-2-oleoyl-GPC was significantly increased in the feces of children with LA-associated respiratory endotypes (*p=0,011,* Wilcoxon signed-rank test) (**Figure 4B**), and was positively correlated with FEV_1_ (*n=155, R=0.16, p=0.048*; **Figure 4C**) and X5 (reactance at 5 Hz, a measure of respiratory system elastance) as measured by impulse oscillometry (IOS) (*n=155, R=0.19, p=0.016*; **Figure 4D**), and negatively correlated with the measurements R5 (respiratory resistance*. n=155, R=-0.18, p=0.019*; **Figure 4E**) and XA (reactance area*. n=155, R= -0.21, p=0.008*; **Figure 4F**) at 9 years of age, suggesting phosphatidylcholines originating in the gastrointestinal tract may influence lung function.

**Figure 4.**
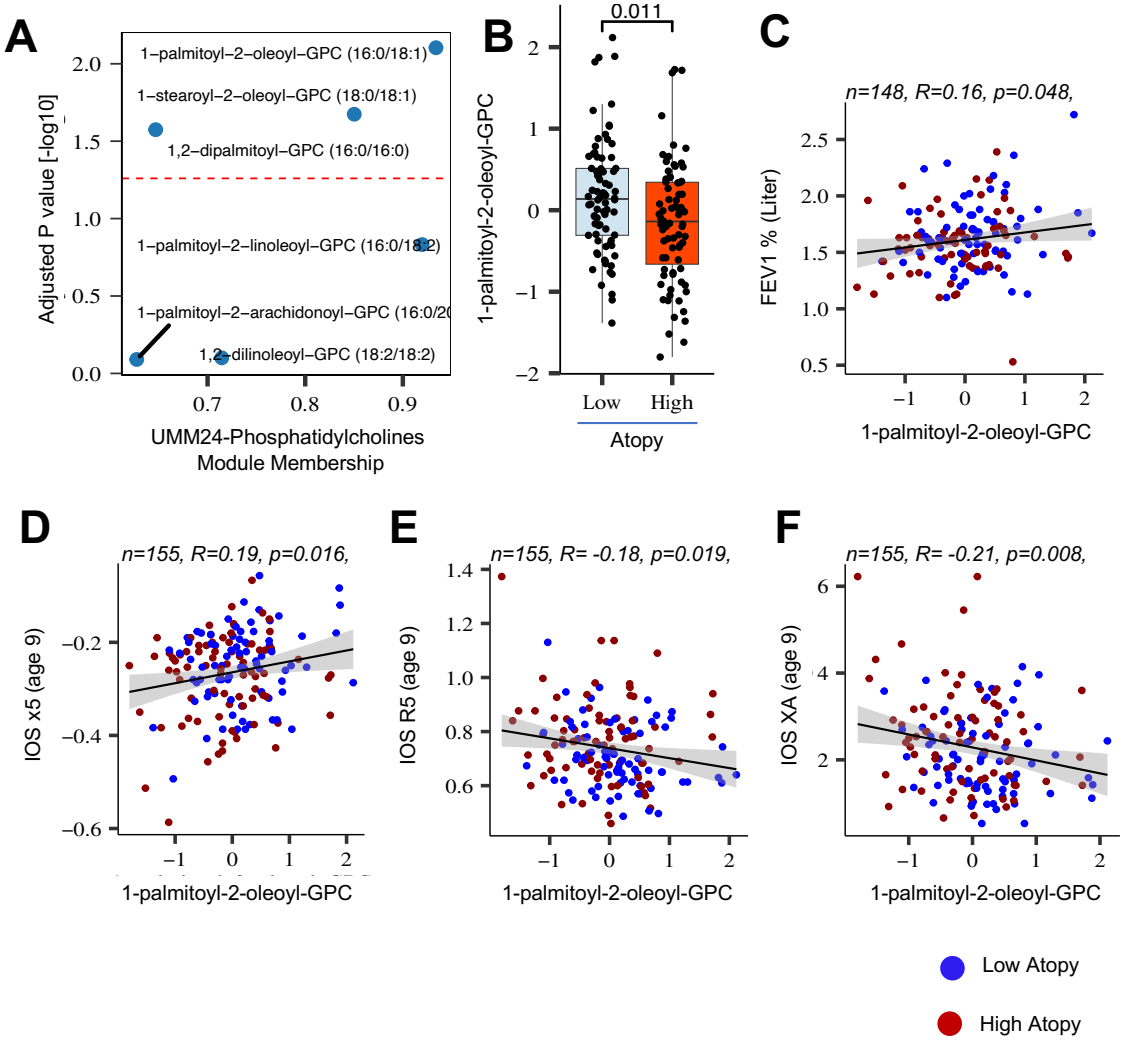
**a,** Scatterplot of metabolite significance (based on *p values* from *Pearson’s correlations* with FEV_1_ data at 9 years) versus module membership (MM) of the six phosphatidylcholine metabolites in the UMM24 metabolic module. Metabolites with a value of *p<0.05*, significantly discriminate LA from HA-associated respiratory endotypes. Module membership value indicates the degree of inter-connectedness of a specific metabolite to other metabolites in the module (higher MM value indicates greater inter-connectedness). **b,** Children with LA-associated respiratory endotypes had higher concentration of fecal 1-palmitoly-2-oleoyl-GPC. Boxplot show the median (center line), 25th and 75th percentiles (box bounds), and whiskers extend to values within 1.5× the interquartile range. **c,** Abundance of 1-palmitoly-2-oleoyl-GPC significantly correlates with FEV_1_ **d,** IOS X5, **e,** IOS R5, and **f,** IOS XA at 9 years-old age (*p<0.05*; *Pearson’s correlation).* n=155 (LA=77, HA=78).

### Fecal lysophospholipids associate with peanut oral immunotherapy-induced remission

A lysophospholipid module (UMM16) was significantly higher in children with LA-associated respiratory endotypes (**Figure 3B**). Emerging studies showed that lysophospholipids may be protective in food allergy and asthma^33^. To validate our findings, we leveraged an untargeted metabolomics study from an independent cohort of food (peanut protein) allergic children (**see Table S9**) enrolled in the IMPACT Peanut Oral Immunotherapy (POIT) clinical trial (NCT01867671)^34^, which yielded three distinct outcomes; children who developed i) desensitization and remission (**D+R+**), ii) desensitization but no remission (**D+R-**), and iii) no desensitization and no remission (**D-R-**)^34^. We used WGCNA analyses on the IMPACT metabolomics data and identified 50 untargeted metabolite modules including two lysophospholipid modules associated with peanut allergy remission. The IMPACT lysophospholipid modules were significantly enriched in children who developed oral-immunotherapy-induced remission (D+R+ group) compared to children who did not develop remission (D+R- & D-R- groups)^35^ and contained 41 metabolites including 30 phospholipids and lysophospholipids (**Figure 5A & 5B**). Interestingly, 23 of the 29 (79%) metabolites in the URECA lysophospholipid module (UMM16) were identical and present in the IMPACT lysophospholipid modules including 1-stearoyl-GPE (18:0)*, 1-oleoyl-GPE (18:1), 1-palmitoyl-GPI (16:0), 1-palmitoyl-GPS (16:0), 1-stearoyl-GPI 18:0, 1-stearoyl-GPS (18:0), and 1-stearoyl-GPC (18:0) (**Table S8**). Previous studies reported that lysophospholipids can bind to food allergens and affect their interaction with antigen presenting cells changing their allergenicity^36^. Supporting this, we identified strong negative correlations between both IMPACT lysophospholipid modules and peanut-specific/total IgE ratio (*n=43, R= -0.46, p=0.001,* **Figure 5C**), and (*n=43, R=-0.30, p=0.047,* **Fig**ure **5D**). Overall, untargeted metabolomic analyses conducted on two independent cohorts of children confirmed that lysophospholipid metabolites inversely associated with atopic phenotypes.

**Figure 5.**
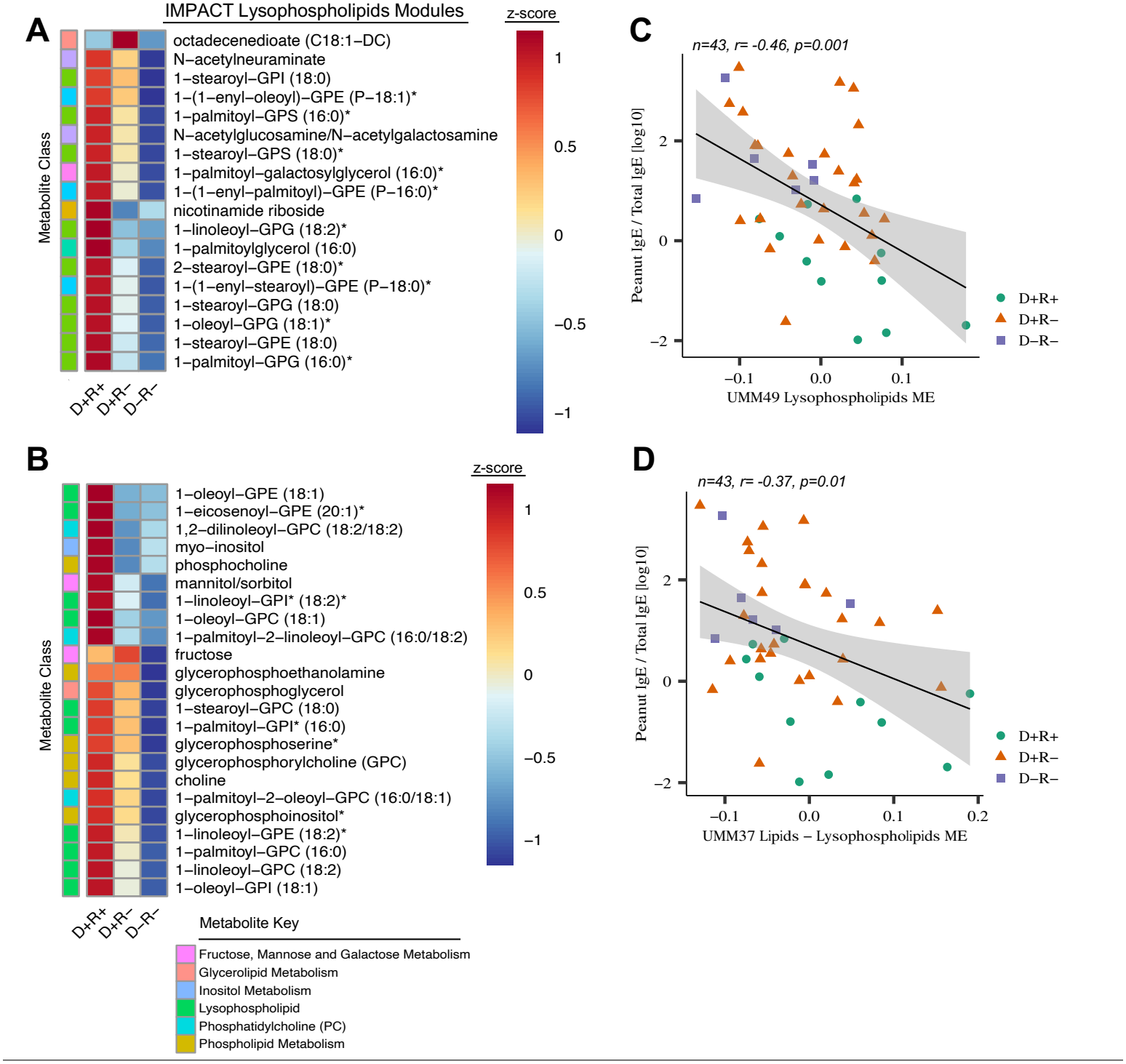
Fecal lysophospholipids associate with peanut oral immunotherapy-induced remission. **a,b,** Relative abundance of each metabolite of IMPACT lysophospholipid modules in each POIT-outcome groups (D+R+, D+R-, and D-R-). Blue colors represent lower z-scores thus low abundance and red colors represent high z-score and higher abundance. Error bars represent standard deviation. **c,d,** IMPACT lysophospholipid modules negatively correlate with Peanut-Specific IgE to total IgE ratio (*p< 0.05*, *Spearman’s correlation*). D+R+: Desensitized and Remission, D+R-+: Desensitized no Remission, and D-R-+: Not Desensitized and no Remission.

### Fecal phosphatidylethanolamines correlate with airway epithelial gene expression profiles

Previously, using a latent class mixed model^7^, URECA children were categorized into four distinct longitudinal wheezing (transient decrease, low, medium and high) and atopy (low, medium, high, and low-late decrease) trajectories. We found that the wheezing trajectory associates with three lipid modules. The UMM21-Steroids and secondary bile acids module was decreased in children with low and transient wheezing trajectories (**Figure S3A**). In contrast, the UMM44-Secondary bile acids (**Figure S3B**) module was increased in those children. Notably, the UMM31 phosphatidylethanolamines module was significantly associated with both respiratory atopy endotypes and longitudinal wheezing and atopy trajectories (**Figure 3A**). This module, which includes four phosphatidylethanolamines (**Figure 6A**), was consistently elevated in children with LA-associated respiratory endotypes (*p=0.05,* **Figure 3D**), as well as in those with low wheezing (*p=0.02*, **Figure 6B**) and low atopy (*p=0.03*, **Figure 6C**) trajectories.

**Figure 6.**
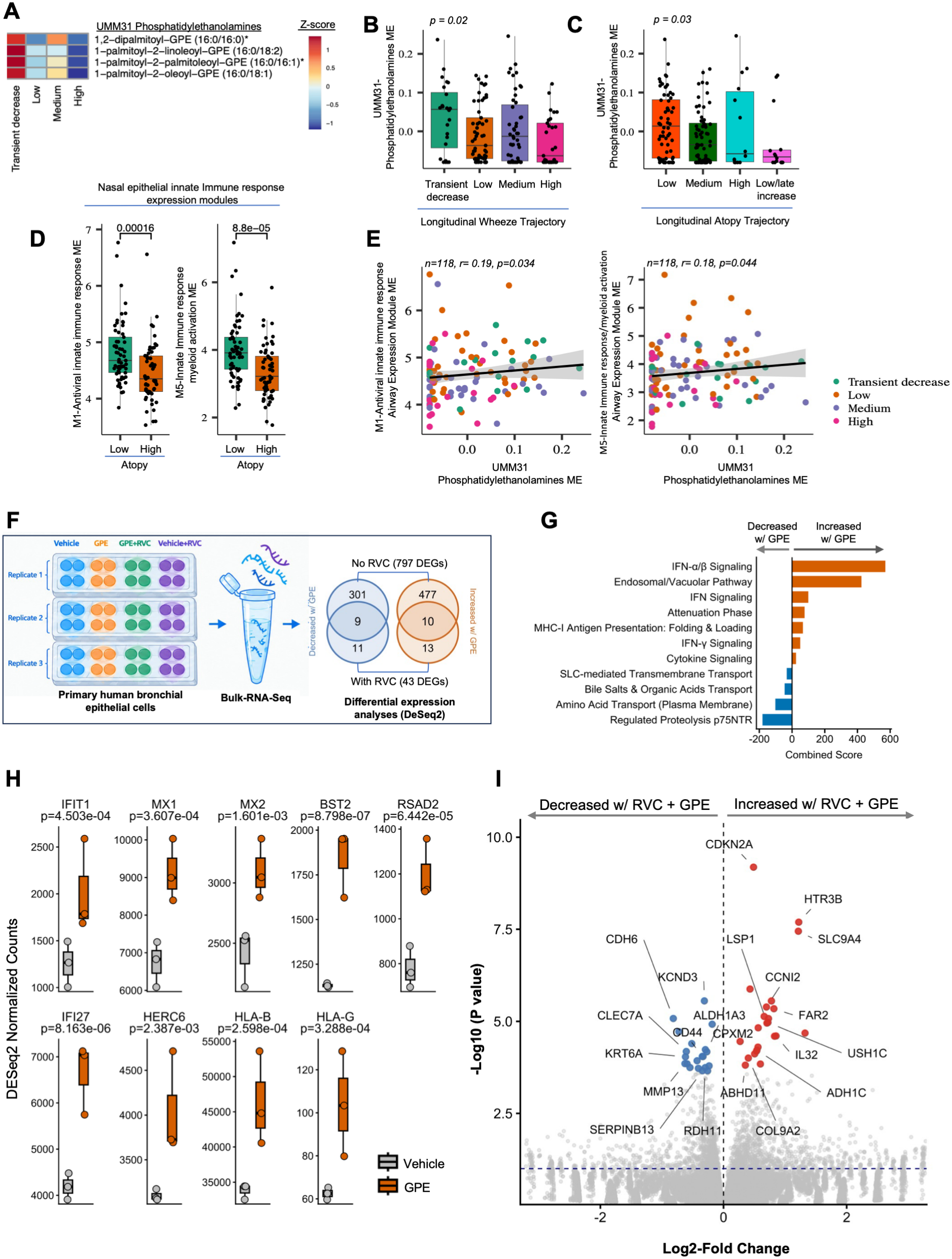
Phosphatidylethanolamines positively correlate with airway epithelial innate immune response gene expression modules. **a,** Relative abundance of each metabolite in the UMM31 module between longitudinal wheezing trajectories. Blue colors represent low z-score, and red colors represent z-score. **b,** The UMM31 phosphatidylethanolamines module is enriched in children with better wheezing and **c,** atopy trajectories. **d,** Differences of the mean relative expression of the two innate-immune response-associated nasal epithelial gene expression modules between with LA versus HA-associated respiratory endotypes. Boxplots show the median (center line), 25th and 75th percentiles (box bounds), and whiskers extend to values within 1.5× the interquartile range. **e,** The UMM31 module eigengene positively correlates with M1-antiviral innate immune response, and M5 innate immune response/myeloid activation nasal epithelial gene expression module eigengenes (*p< 0.05*, *Spearman’s correlation*). **f,** Experimental schematic depicting ex vivo exposure of differentiated human bronchial epithelial cells (3 biological replicates) to 1-palmitoyl-2-oleoyl-sn-glycero-3-phosphoethanolamine (16:0/18:1-GPE) with and without RV-C challenge, followed by bulk RNA sequencing and DESeq2 differential gene expression analysis. Venn diagrams show the number of differentially expressed genes (DEGs) increased and decreased with GPE treatment in the absence of RV-C (797 DEGs total) and with RV-C infection (43 DEGs total) at p.fdr < 0.1. **g,** Reactome pathway enrichment analysis of GPE-regulated genes in the absence of RV-C infection, showing significantly enriched pathways among genes increased (orange) and decreased (blue) with GPE treatment (combined score). **h,** DESeq2 normalized counts for selected antiviral innate immune and MHC class I genes significantly upregulated by GPE treatment versus vehicle in the absence of RV-C challenge (IFIT1, MX1, MX2, BST2, RSAD2, IFI27, HERC6, HLA-B, HLA-G). Orange boxes represent GPE-treated cells and grey boxes represent vehicle-treated cells. Adjusted p-values shown above each comparison. **i,** Volcano plot of differentially expressed genes in GPE-treated versus vehicle-treated cells during RV-C infection (RV-C + GPE vs RV-C + Vehicle). Red dots indicate significantly upregulated genes (p.fdr < 0.1) and blue dots indicate significantly downregulated genes (p.fdr < 0.1). Dashed horizontal line indicates p.fdr = 0.1 threshold. Key genes are labeled.

Phospholipids regulate cellular signaling networks essential for mounting an effective innate immune response^37^. Gut microorganisms, their metabolites and immune cells trained in the gut environment can travel to the lungs and impact airway immunity^3^. Importantly, emerging evidence indicates that specific gut microbial phosphatidylethanolamines can affect innate immune function^17^. Thus, we hypothesized that the UMM31-phosphatidylethanolamine module that distinguished children with distinct atopy and wheezing endotypes (**Figure 3A**) relate to airway innate immune responses.

To test this, we used bulk RNA-sequencing analyses previously generated on nasal epithelial samples from URECA children, which identified 28 distinct gene expression modules including two innate-immune modules which showed significantly different patterns of expression across distinct respiratory endotypes^15^. M1-Antiviral innate immune response, and M5-Innate immune response/myeloid activation airway epithelial gene expression modules were significantly enriched in children with LA-associated respiratory endotypes^15^ (**Figure 6D**). We observed that the UMM31-phosphatidylethanolamine module showed significant correlations with these two gene expression modules (*R=0.19, p=0.034* for M1; and *R=0.19, p=0.044* for M5, n*=*118. **Figure 6E**). We also observed significant associations between several other metabolite modules that distinguish LA versus HA-associated respiratory endotypes and distinct longitudinal wheezing and atopy trajectories, and several airway epithelial gene expression profiles (**Figure S3C**), including the M21-*MUC5AC* mucus hypersecretion gene expression module that was significantly enriched in children with HA-associated respiratory endotypes (**Figure S3D**). Interestingly, the UMM16-lysophospholipid module which associated with LA-associated respiratory endotypes, was also negatively correlated with the M21-*MUC5AC* mucus hypersecretion (n*=118, R=0.26, p=0.04*) airway transcriptional module (**Figure S3E**). *MUC5AC* contributes to airway plugging in allergic asthma^38^, suggesting that fecal phospholipids may affect airway patency and function.

### Fecal phosphatidylethanolamines modulate atopic and antiviral gene expression in human bronchial epithelial cells

To investigate the mechanistic basis of the associations between fecal GPEs and airway antiviral innate immune gene expression modules observed in URECA children (**Figure 6E**), we performed *ex vivo* experiments exposing cultured primary human bronchial epithelial cells differentiated at air-liquid interface (**ALI**) to 1-palmitoyl-2-oleoyl-GPE (**16:0/18:1-GPE**), the hub metabolite of the UMM31 (see Fig. 6A), with or without rhinovirus C15 (RV-C) challenge as we previously described^39^. RNA sequencing was performed following 16:0/18:1-GPE exposure and 32 hours of RV-C infection, corresponding to approximately two viral replication cycles. Differential gene expression analysis was performed using DESeq2^40^ between 16/0:18/1-GPE and vehicle (DMSO) and with and without RV-C challenge. Without RV-C infection, 16/0:18/1-GPE produced a coherent and reproducible transcriptional program in differentiated bronchial epithelial cells with 797 differentially expressed genes at p.fdr < 0.1 (487 upregulated, 310 downregulated **Table S11 & Figure 6F**) that directly supports the clinical associations observed in URECA children.

To characterize the broader transcriptional programs regulated by 16:0/18:1-GPE, we performed pathway enrichment analysis on 487 upregulated and 310 downregulated genes in uninfected cells. Strikingly, 16:0/18:1-GPE increased expression of genes in interferon (**IFN**)-α/β Signaling, Endosomal/Vacuolar Pathway, IFN Signaling, MHC-I Antigen Presentation (Folding and Loading), IFN-γ Signaling, and Cytokine Signaling pathways, collectively indicating activation of a coordinated antiviral innate immune transcriptional program in bronchial epithelial cells (**Figure 6G**). The dominant enrichment of IFN Signaling pathways is consistent with significant upregulation of canonical type I IFN-stimulated effector genes including IFIT1, MX1, MX2, BST2, RSAD2, IFI27, and HERC6 (**Figure 6H**). Enrichment of the Endosomal/Vacuolar Pathway further suggests enhanced innate immune sensing capacity through endosomal pattern recognition receptors, and MHC-I Antigen Presentation (Folding and Loading) enrichment (**Figure 6G**) is consistent with significant upregulation of HLA-B and HLA-G (**Figure 6H**), indicating enhanced capacity to present viral peptides to CD8+ cytotoxic T cells alongside tolerogenic immunomodulation. Furthermore, 16:0/18:1-GPE suppressed TSLP (**Figure S3F**), the upstream epithelial alarmin targeted by tezepelumab (TSLP-blocking antibody for severe asthma) and a key driver of Th2 sensitization^41,42^, and IL-19 (**Figure S3F**), an IL-10 family cytokine that amplifies epithelial alarmin production^43^. Conversely, 16:0/18:1-GPE decreased expression of genes enriched in regulated proteolysis p75NTR, amino acid transport, bile salts and organic acids transport, and SLC-mediated transmembrane transport pathways (**Figure 6H**), suggesting a shift in epithelial metabolic programs toward immune activation.

We next examined the transcriptional response of 16:0/18:1-GPE-treated bronchial epithelial cells during RV-C infection. In this context, 16:0/18:1-GPE induced 43 differentially expressed genes (**DEGs**) at p.fdr < 0.1 (23 upregulated, 20 downregulated; **Table S11 & Figure 6I**). Importantly, 16:0/18:1-GPE upregulated IL-32, a pro-inflammatory cytokine that amplifies innate antiviral responses and activates NK cells against virally infected cells^44^, and CDKN2A, a p16/p14ARF tumor suppressor^45^ that is suppressed during rhinovirus infection (**Figure S3G**). These findings suggest that 16:0/18:1-GPE may counteract rhinovirus-driven suppression of antiviral epithelial defense. Phospholipid-mediated downregulation of MMP13, (drives airway extracellular matrix remodeling^46^ and mucus hypersecretion^47^) and CD44, (facilitates Th2 cell activation, group 2 innate lymphoid cells (ILC2) recruitment, and eosinophil migration into the airway^48^), were maintained during RV-C infection (**Figure S3G**), consistent with our clinical observation that fecal GPEs are enriched in low atopy URECA children and inversely associated with Th2-associated and mucus secretion airway gene expression modules (**Figure S3C**). Finally, 16:0/18:1-GPE consistently regulated a core set of 19 genes (**Table S11)** in both infected and uninfected cell samples - 10 upregulated (CDKN2A, HTR3B, SLC9A4, USH1C, LSP1, CCNI2, CPXM2, ADH1C, COL9A2, ABHD11) and 9 downregulated (MMP13, CDH6, SERPINB13, CLEC7A, CD44, KRT6A, KCND3, ALDH1A3, RDH11) - representing the most robust and context-independent transcriptional signature of 16:0/18:1-GPE on primary bronchial epithelial cells. Taken together, these *ex vivo* findings demonstrate that 16:0/18:1-GPE, the hub metabolite of the UMM31 fecal phosphatidylethanolamine module enriched in low atopy URECA children, can reprogram bronchial epithelial cells toward a coordinated antiviral innate immune state by activating IFN-α/β signaling, MHC-I antigen presentation, and NK cell regulatory programs *in vitro*, while simultaneously suppressing T2-atopic inflammatory gene expression and therapeutically validated alarmin pathways.

## Discussion

Socioeconomically disadvantaged children who reside in urban environments in the United States experience the highest rates of asthma and associated morbidity^49^, yet the mechanisms linking gut microbial functional capacity to allergic airway endotypes later in childhood, particularly those that offer airway protection, remain poorly studied. The four cities participating in the URECA study primarily enroll families with low household income, where food insecurity and poor access to fresh, unprocessed foods are prevalent. Suboptimal dietary exposures during early life may result in a gut microbiome depleted of beneficial microbes and their immunomodulatory metabolites^50^, thereby compromising immune tolerance and potentially contributing to the high burden of allergic diseases in these populations.

We performed a comprehensive microbiome analysis of 345 children enrolled in the deeply phenotyped URECA birth cohort to elucidate the relationship between the gut microbiome and atopic respiratory endotypes in school-age (nine years old) children living in low-income urban environments. Our integrated multi-omics analyses, encompassing shotgun metagenome, 16S rRNA sequencing, untargeted metabolomics, and airway epithelial transcriptomics revealed that fecal phospholipids may play a critical role in modulating atopy severity by influencing host innate immunity and lung function by affecting lung surfactant composition. Metabolite network analyses revealed associations between distinct fecal phospholipids, atopy and wheezing trajectory. These associations were further supported by correlations with airway gene expression modules related to wheezing and innate immune responses.

Phospholipids are diverse cell-wall components, derived from diet, host or the gut microorganisms^51^, and have immunogenic properties on innate and adaptive immune cells^8^. Emerging studies suggest that gut microbial phospholipids may play a pivotal role in modulating inflammation and antiviral immunity in distal organs^52–55^. Phospholipids possess immunomodulatory properties that influence both innate and adaptive immune responses^8^, affect intestinal gene expression^56^, serve as pulmonary surfactants^29^, and have been associated with improved lung function^57^, reduced asthma symptom severity^58^, and a lower risk of food allergy^33^. Additionally, phospholipids can bind directly to influenza A and RSV viruses and block their interactions with airway cells, thereby preventing viral replication *in vitro*^59^. Microbial cell membranes contain phospholipids, with glycerol-phosphatidylethanolamines being the dominant phospholipid in most bacteria^60^. Gut microbiome composition can affect the phospholipid pool, potentially affecting innate immune responses. However, the immunogenic effects of phospholipids are highly specific. For example, the gut symbiont *Akkermansia muciniphila* regulates human immune responses in various contexts^61,62^. Its immunogenic activity is recapitulated by a cell membrane-derived diacyl-phosphatidylethanolamine containing two branched fatty acid chains, exhibiting a highly restricted structure-activity relationship. This immune signaling requires the toll-like receptor TLR2-TLR1 heterodimer and robustly induced TNF-α^17^.

In a previous study, URECA children with a high-wheezing respiratory endotype had a decreased expression of innate immune and antiviral pathways as well as myeloid genes^15^. In our analyses, the UMM31 phosphatidylethanolamine module (increased in children with low wheezing and atopy trajectory) positively correlated with innate immune response/myeloid activation, and antiviral innate immune response airway epithelial gene expression modules, suggesting that phosphatidylethanolamine derived from the gastrointestinal tract may have a systemic effect on immune response to viral infection, a key trigger for asthma exacerbations in pediatric populations^63^.

Notably, URECA children with transient and high wheezing trajectories exhibited similar patterns of wheezing at age two. However, over the subsequent eight years, these trajectories diverged: wheezing decreased in some children and persisted in others, who also tended to have early onset atopy. These shifts suggest the presence of yet unidentified cellular and environmental drivers that influence disease progression during this critical window of immune development. Our results indicate that children with transient vs. high (persistent) wheeze trajectories also markedly differ in the abundance of specific fecal phosphatidylethanolamine metabolites. These differences may be shaped by diet, microbiome composition, or both. Children living in socioeconomically disadvantaged urban environments frequently lack access to nutrient- and fiber-rich diets during early life, a period essential for establishing immune homeostasis^64,65^, and highly processed food consumption in childhood is associated with asthma development^66^. The four urban study sites in URECA predominantly enroll low-income families, where food insecurity and limited access to fresh, unprocessed foods are common. Such dietary limitations may have contributed to an altered gut microbiome with reduced capacity to generate immunomodulatory metabolites, thereby impairing immune tolerance and increasing susceptibility to allergic diseases in these high-risk populations.

Limitations of this study include usage of nasal epithelial cell samples, which may not fully reflect lower airway pathology, due to the inaccessibility of lower airway specimens from URECA children. However, recent studies have showed that analyzing upper airway epithelial cells serves as a useful proxy for the lower airway and can provide important insights into mechanisms of childhood asthma^67–69^. Moreover, airway gene expression profiling was performed on nasal epithelial cells collected at 11 years of age, whereas clinical outcomes were defined at age 10 and stool samples were collected at age 9. Given the gradual nature of microbiome and immune maturation in later childhood, we believe the observed associations still offer meaningful insights into the interplay between the gut microbiome and airway immune responses in pediatric asthma. Importantly, the gut microbiota was assessed at age 9, near the end of the longitudinal respiratory endotype classification at age 10. This raises the possibility that asthma and/or allergic disease may have influenced gut microbial composition, potentially through mechanisms such as allergic inflammation, medication use, dietary restrictions, or behavioral changes. Therefore, some associations observed in this study may reflect reverse causation i.e., disease status shaping the microbiota, rather than gut microbial metabolites contributing to the development of asthma or atopy. Importantly, our analyses relied on single time-point sampling, which may not fully capture the temporal dynamics of microbiome-metabolome-immune interactions, and despite careful quality control, potential batch effects across multi-omics platforms cannot be fully excluded. Although the URECA cohort primarily represents socioeconomically disadvantaged urban children, we note that validation of our findings in the IMPACT cohort, where fecal lysophospholipids were also found to be inversely correlated with IgE levels, supports the generalizability of our findings more broadly to atopic populations. This suggests that phospholipid dysfunction is more likely driven by microbiome composition and/or allergic immune responses, rather than socioeconomic context alone.

Future studies will be needed to disentangle whether altered fecal phospholipid signatures in children with distinct atopic endotypes primarily reflect dietary intake, host metabolism, or gut microbial biosynthesis. To address this, mechanistic experiments are needed, including colonization of germ-free mice with fecal microbiota from children with divergent atopy and wheezing phenotypes, to directly test whether microbial phospholipids modulate airway immunity. In parallel, analyses of larger ongoing longitudinal clinical allergy and asthma studies such as the CANOE^70^ and SunBEAm^71^ birth cohorts will be critical to determine whether fecal phospholipid concentrations reproducibly distinguish asthma and atopy phenotypes across diverse pediatric populations. Importantly, future clinical trials should also consider incorporating food frequency questionnaires into study design to assess the contribution of dietary phospholipid intake to these associations.

In conclusion, our data identifies fecal microbiome signatures related with distinct respiratory endotypes in atopic children and offer data indicating that fecal lysophospholipids play a role in regulating airway response to viral infection and allergic inflammation. These observations offer a rationale for interventional studies aimed at modifying the gut microbiome to impact lung function, wheezing illnesses, and respiratory health. Such studies could offer additional insights into mechanisms underlying the gut-airway axis and identify treatment approaches for primary or secondary prevention of atopy-mediated respiratory conditions.

## STAR Method

### Clinical data collection

Recruitment of the URECA cohort and collection of demographic and clinical data was reported previously^18^. Stool samples were collected from 9-years-old participants at home and stored at clinical collection sites at -80 °C. Nasal cells (ciliated epithelial cells 95 ± 5%, non-ciliated epithelial cells 1 ± 2%, leukocytes 4 ± 4%) were obtained at the 11-year visit by brushing the anterior turbinate with a cytology brush (Cyto-Soft Cytology Brush CYB-1, #S7766-1A; Cardinal Health, Dublin, Ohio)^69^. RNA was extracted and sequenced to analyze gene expression as previously described^25^. Maternal questionnaires were collected prenatally, and postnatal children’s questionnaires were administrated by parents every three months through ten years of age. Annual questionnaires, pulmonary function testing, anthropomorphic measurements, and phlebotomy were performed during annual visits. Spirometry and impulse oscillometry were performed annually starting from 3 years. Details about the IMPACT peanut oral immunotherapy trial, including sample collection, clinical outcomes^34^, network (module) analyses on IMPACT metabolomics data were previously published^35^.

### Sample sizes

We received stool samples from 426 participants; all underwent DNA extraction and 16S rRNA sequencing. High-quality 16S rRNA sequencing data were successfully generated for only 376 participants, as some samples failed due to insufficient DNA, failed PCR, or did not pass the quality filtering and rarefaction (35,000 reads/samples). Three hundred and forty-five (345) out of 376 participants were atopic and had a previously defined respiratory endotype⁶. For cost-efficiency, we included all samples from children with HW-HA-LF (n=42) and LW-LA (n=46) respiratory endotypes and randomly selected 69 additional samples from other endotype groups (n=157 in total) for shotgun metagenomic sequencing from among those samples with available remaining DNA material-extracted for 16S rRNA sequencing analysis. Of these, 155 samples yielded high-quality sequencing data. Selection criteria included having sufficient material for both metagenomic and metabolomic profiling. For untargeted metabolomics, we included the same 157 samples selected for metagenomics. Bulk RNA-sequencing had previously been performed on nasal epithelial samples, and 118 participants with paired metabolomic and metagenomic data were included in our integrated analyses.

### DNA extraction, 16S rRNA library preparation and sequencing

DNA was extracted from all stool samples using a modified cetyltrimethylammonium bromide (CTAB) buffer extraction protocol as previously described^6,72^. The variable region 4 (V4) of the 16S rRNA gene was amplified using 2 ng μl^−1^ of DNA template using 515F and 806R primer pairs as previously described^73^. Amplicon concentrations were normalized using SequalPrep™ Normalization Plate Kit (Thermofisher Scientific), quantified using the Qubit 2.0 Fluorometer and the dsDNA HS Assay Kit (Life Technologies) and pooled at 5 ng per sample which was purified using AMPure SPRI beads (Beckman Coulter). 2 nM of library was spiked with 30% of PhiX control v3 (Illumina). The denatured libraries and PhiX were diluted to 20 pM, and 1.5 pM were loaded onto the Illumina NextSeq 500/550 v2.5 High Output cartridge.

Sequence data was processed as previously described^74^. Forward and reverse reads were demultiplexed by using Quantitative Insights Into Microbial Ecology (QIIME 1.9.1)^75^. As recommended by the Divisive Amplicon Denoising Figure SAlgorithm 2Figure S (DADA2) v1.16 protocol in R, with the following modifications: reads were retained only if they had a maximum expected error of two and a minimum length of 150 base pairs (bp), using the *filterAndTrim* function in the *dada2* package^76^. Reads were dereplicated and errors were learned on 1 × 10^8^ reads, from samples chosen at random. Finally, chimeras were identified using the ‘‘consensus’’ method. Paired reads were merged with a minimum overlap of 25 bp, and reads were aggregated into a count table. Any V4 sequences abnormally short or long (±5 bp from the most frequently observed bp length; here: 253 bp) were also removed. Taxonomic classifications were assigned to Sequence Variants (SVs) using *assignTaxonomy* in the *dada2* package and an 80% bootstrap cutoff, utilizing the SILVA v132 database^77^, and species identification with *assignSpecies* at 100% identity. All species achieving an exact match were recorded. Once these steps were completed for each run, all runs were combined into a complete SV table. A phylogenetic tree was constructed using *phangorn*^78,79^ and *DECIPHER* packages^80^. The SV table was then filtered only to variants belonging to the kingdom Bacteria. Variants were also removed if they were present in less than 0.001% of the total number of observed sequences reads. Next, potential contaminants based on SVs present in negative controls were removed. Specifically, SVs were removed if they were present in greater than 15% of the negative controls and less than 15% of the samples^74^. For the remaining sequence variants in negative controls, the mean of the read count for each was calculated, rounded upward to the nearest whole number and subtracted for each of these SVs in the dataset. Data was representatively rarefied at 35,000 reads per sample, a level selected to optimize sample count and community coverage.

### Metagenomic processing and data analysis

Extracted DNA was sent to the Omega Bioservices Sequencing Laboratory (Norcross, GA, USA) for shotgun metagenome sequencing. DNA concentration was measured using the QuantiFluor dsDNA System on a Quantus Fluorometer (Promega, Madison, WI, USA). A Kapa Biosystems HyperPlus kit (Kapa Biosystems, Wilmington, MA, USA) was used for library construction. Briefly, 50ng of genomic DNA was enzymatically sheared according to the manufacturer’s instructions. DNA fragment ends were repaired, 3’ adenylated, and ligated to adapters. The resulting adapter-ligated libraries were PCR-amplified. PCR reactions were carried out using the following protocol: an initial denaturation step performed at 98°C for 45s followed by 5 cycles of denaturation (98°C, 15 s), annealing (60°C, 30 s) and extension (72°C, 30 sec), and a final elongation of 1 minute at 72°C. PCR product was cleaned up from the reaction mix with Mag-Bind RxnPure Plus magnetic beads (Omega Bio-tek, Norcross, GA). The libraries were quantified and qualified using the D1000 ScreenTape on an Agilent 2200 TapeStation instrument. The libraries were normalized and pooled for multiplexed sequencing on an Illumina HiseqX10 sequencer (Illumina, San Diego, CA, USA) using the pair-end 150bp run format targeting minimum 60,000,000 raw reads per sample in total. Raw sequences from all lanes were merged into a concatenated file for each sample, which generated a mean of 109.7 million reads per sample (median 96.5 million; range 68.9–504.3 million). Sequencing quality was high across all samples, with a mean Q30 score of 91.9% and a mean Phred quality score of 35.6, and human reads were identified and removed using bbTools v38.73 with the hg38 human reference genome prior to downstream microbial analyses.

Raw FASTQ files underwent FASTQC^81^ and quality and contaminant filtering using *bbTools* v38.73. Specifically, *bbduk* (v38.73) (https://sourceforge.net/projects/bbmap/) trimmed Illumina adapters, removed any PhiX contamination, filtered low-quality sequences, and employed trimming after a Q score less than 15 from both the 3′ and 5′ directions. Finally, *bbmap* removed reads mapping to the human genome using GRCh38^82^ as the reference database. All analyses were performed on quality-filtered reads. HUMAnN 3.0 pipeline was used to identify genes^83^, level4ECs and functional MetaCyc pathways from the short-reads, and to normalize outputs into copies per million (CPM).

Taxonomic classification of metagenomic reads was conducted using Kraken2, a k-mer-based tool designed to efficiently and accurately assign reads to taxonomic labels. The Kraken2 database (v.2021), encompassing genomes from bacteria, archaea, viruses, fungi, and other eukaryotes, was used for classification. The analysis was conducted on paired end reads, using a confidence threshold of 0.95 to ensure robust taxonomic assignments. The raw taxonomic counts for each sample were imported into a phyloseq object for downstream analysis.

### Untargeted metabolomics analyses

157 samples including the 155 samples that went through shotgun-metagenome sequencing analyses were available for untargeted metabolomics analyses. Investigators were blinded to clinical outcome data prior to sample submission, and stool samples were submitted in randomized order to minimize systematic bias. Two hundred milligrams of stool per sample was submitted to Metabolon Inc. (Durham, NC) for ultrahigh performance liquid chromatography/tandem mass spectrometry (UPLC–MS/MS) and gas chromatography–mass spectrometry (GC–MS) using their standard protocol (http://www.metabolon.com) as described below.

#### Sample Accessioning

Following receipt, samples were inventoried and immediately stored at -80°C. Each sample received was accessioned into the Metabolon LIMS system and was assigned by the LIMS a unique identifier that was associated with the original source identifier only. This identifier was used to track all sample handling, tasks, results, etc. The samples (and all derived aliquots) were tracked by the LIMS system. All portions of any sample were automatically assigned their own unique identifiers by the LIMS when a new task was created; the relationship of these samples was also tracked. All samples were maintained at -80°C until processed.

#### Sample Preparation

Samples were prepared using the automated MicroLab STAR® system from Hamilton Company. Several recovery standards were added prior to the first step in the extraction process for QC purposes. To remove protein, dissociate small molecules bound to protein or trapped in the precipitated protein matrix, and to recover chemically diverse metabolites, proteins were precipitated with methanol under vigorous shaking for 2 min (Glen Mills GenoGrinder 2000) followed by centrifugation. The resulting extract was divided into five fractions: two for analysis by two separate reverse phase (RP)/UPLC-MS/MS methods with positive ion mode electrospray ionization (ESI), one for analysis by RP/UPLC-MS/MS with negative ion mode ESI, one for analysis by HILIC/UPLC-MS/MS with negative ion mode ESI, and one sample was reserved for backup. Samples were placed briefly on a TurboVap® (Zymark) to remove the organic solvent. The sample extracts were stored overnight under nitrogen before preparation for analysis.

#### QA/QC

Several types of controls were analyzed in concert with the experimental samples: a pooled matrix sample generated by taking a small volume of each experimental sample (or alternatively, use of a pool of well-characterized human plasma) served as a technical replicate throughout the data set; extracted water samples served as process blanks; and a cocktail of QC standards that were carefully chosen not to interfere with the measurement of endogenous compounds were spiked into every analyzed sample, allowed instrument performance monitoring and aided chromatographic alignment. Tables 1 and 2 describe these QC samples and standards. Instrument variability was determined by calculating the median relative standard deviation (RSD) for the standards that were added to each sample prior to injection into the mass spectrometers. Overall process variability was determined by calculating the median RSD for all endogenous metabolites (i.e., non-instrument standards) present in 100% of the pooled matrix samples. Experimental samples were randomized across the platform run with QC samples spaced evenly among the injections.

#### Ultrahigh Performance Liquid Chromatography-Tandem Mass Spectroscopy (UPLC-MS/MS)

All methods utilized a Waters ACQUITY ultra-performance liquid chromatography (UPLC) and a Thermo Scientific Q-Exactive high resolution/accurate mass spectrometer interfaced with a heated electrospray ionization (HESI-II) source and Orbitrap mass analyzer operated at 35,000 mass resolution. The sample extract was dried then reconstituted in solvents compatible to each of the four methods. Each reconstitution solvent contained a series of standards at fixed concentrations to ensure injection and chromatographic consistency. One aliquot was analyzed using acidic positive ion conditions, chromatographically optimized for more hydrophilic compounds. In this method, the extract was gradient eluted from a C18 column (Waters UPLC BEH C18-2.1×100 mm, 1.7 µm) using water and methanol, containing 0.05% perfluoropentanoic acid (PFPA) and 0.1% formic acid (FA). Another aliquot was also analyzed using acidic positive ion conditions; however, it was chromatographically optimized for more hydrophobic compounds. In this method, the extract was gradient eluted from the same afore mentioned C18 column using methanol, acetonitrile, water, 0.05% PFPA and 0.01% FA and was operated at an overall higher organic content. Another aliquot was analyzed using basic negative ion optimized conditions using a separate dedicated C18 column. The basic extracts were gradient eluted from the column using methanol and water, however with 6.5mM Ammonium Bicarbonate at pH 8. The fourth aliquot was analyzed via negative ionization following elution from a HILIC column (Waters UPLC BEH Amide 2.1×150 mm, 1.7 µm) using a gradient consisting of water and acetonitrile with 10mM Ammonium Formate, pH 10.8. The MS analysis alternated between MS and data-dependent MS^n^ scans using dynamic exclusion. The scan range varied slighted between methods but covered 70-1000 m/z. Raw data files are archived and extracted as described below.

#### Bioinformatics

The informatics system consisted of four major components, the Laboratory Information Management System (LIMS), the data extraction and peak-identification software, data processing tools for QC and compound identification, and a collection of information interpretation and visualization tools for use by data analysts. The hardware and software foundations for these informatics components were the LAN backbone, and a database server running Oracle 10.2.0.1 Enterprise Edition.

#### LIMS

The purpose of the Metabolon LIMS system was to enable fully auditable laboratory automation through a secure, easy to use, and highly specialized system. The scope of the Metabolon LIMS system encompasses sample accessioning, sample preparation and instrumental analysis and reporting and advanced data analysis. All of the subsequent software systems are grounded in the LIMS data structures. It has been modified to leverage and interface with the in-house information extraction and data visualization systems, as well as third party instrumentation and data analysis software.

#### Data Extraction and Compound Identification

Raw data was extracted, peak-identified and QC processed using Metabolon’s hardware and software. These systems are built on a web-service platform utilizing Microsoft’s .NET technologies, which run on high-performance application servers and fiber-channel storage arrays in clusters to provide active failover and load-balancing. Compounds were identified by comparison to library entries of purified standards or recurrent unknown entities. Metabolon maintains a library based on authenticated standards that contains the retention time/index (RI), mass to charge ratio (*m/z)*, and chromatographic data (including MS/MS spectral data) on all molecules present in the library. Furthermore, biochemical identifications are based on three criteria: retention index within a narrow RI window of the proposed identification, accurate mass match to the library +/-10 ppm, and the MS/MS forward and reverse scores between the experimental data and authentic standards. The MS/MS scores are based on a comparison of the ions present in the experimental spectrum to the ions present in the library spectrum. While there may be similarities between these molecules based on one of these factors, the use of all three data points can be utilized to distinguish and differentiate biochemicals. More than 3,300 commercially available purified standard compounds have been acquired and registered into LIMS for analysis on all platforms for determination of their analytical characteristics. Additional mass spectral entries have been created for structurally unnamed biochemicals, which have been identified by virtue of their recurrent nature (both chromatographic and mass spectral). These compounds have the potential to be identified by future acquisition of a matching purified standard or by classical structural analysis.

#### Curation

A variety of curation procedures were carried out to ensure that a high-quality data set was made available for statistical analysis and data interpretation. The QC and curation processes were designed to ensure accurate and consistent identification of true chemical entities, and to remove those representing system artifacts, mis-assignments, and background noise. Metabolon data analysts use proprietary visualization and interpretation software to confirm the consistency of peak identification among the various samples. Library matches for each compound were checked for each sample and corrected if necessary.

#### Metabolite Quantification and Data Normalization

Peaks were quantified using area-under-the-curve. For studies spanning multiple days, a data normalization step was performed to correct variation resulting from instrument inter-day tuning differences. Essentially, each compound was corrected in run-day blocks by registering the medians to equal one (1.00) and normalizing each data point. For studies that did not require more than one day of analysis, no normalization is necessary, other than for purposes of data visualization. In certain instances, biochemical data may have been normalized to an additional factor (e.g., cell counts, total protein as determined by Bradford assay, osmolality, etc.) to account for differences in metabolite levels due to differences in the amount of material present in each sample. For network and statistical analyses, normalized, imputed, and log transformed area under curve dataset was used.

### Statistical analyses

Statistical analyses were performed in the R statistical programming language version 4.3.2. Phylogenetic diversity (Alpha diversity) was calculated expressed as Shannon diversity index, using the *vegan* (v2.6-4) and *picante* (V1.8.2) packages in R. Wilcoxon tests were calculated in R. For beta-diversity (microbiome composition), distance matrices based on unweighted UniFrac for 16S rDNA data and Euclidian for metabolomics dataset were generated using the ordinate function from *phyloseq* v1.30.0^84^ and ordinated into two-dimensional space using the *pcoa* function from the *ape* v5.3 package^85^. Permutational Multivariate Analysis of Variance tests (*PERMANOVA*; *R*^2^ and *P* values) were generated for independent terms with 1000 permutations using *adonis2* from the *vegan* package v2.5-6^86^. Pearson correlations and *P* values were calculated and corrected for potential confounding factors such as study site, using the cor.test function in R.

Generalized Linear Mixed Models (GLMM) were used to determine differences in microbial taxa, and microbial pathways between distinct respiratory endotypes (i.e. LA versus HA, adjusted for study site and income category) using a custom script (https://github.com/lynchlab-ucsf/lab-code/blob/master/SigTaxa/ManyModelScript.R) that employs multiple mixed effect models (Linear Model, Compound Poisson Linear Model, Poisson, Negative Binomial, and Tweedie) and compared using the Akaike Information Criterion (AIC) before reporting the final estimate and *p* value. False-discovery (FDR) corrections were made using the Benjamini-Hochberg method. Oral antibiotic use was captured via parental report at the age 9 study visit, defined as any oral antibiotic course received in the 12 months prior to stool sample collection (yes/no). Antibiotic use was included as a covariate in all *PERMANOVA* beta-diversity and generalized linear mixed-effects models for differential taxa and pathway analyses. For metabolomics analyses, WGCNA module eigengenes were corrected for oral antibiotic use prior to downstream association analyses.

### Weighted gene correlation network analyses

Co–occurrence networks of metabolites were constructed using weighted gene correlation network analyses (WGCNA) with the R package *WGCNA v1.72-5*^87^ to find modules of highly interconnected, mutually exclusive metabolites. Pearson correlations were used to determine inter–metabolite relationships, where modules are composed of positively correlated metabolites.

We constructed a signed network using specific parameters (power = 7, reassignThreshold = 0, mergeCutHeight = 0.25), by applying hierarchical clustering and topology overlap measures (TOM). The minimum module size was set to four metabolites. Module eigengenes (MEs) were defined as the first principal component of a given module and considered as a representative measure of the joint abundance profile of that module. Each module eigengenes was used to test the association between its respective module and POIT-outcomes using two-sided *ANOVA* in all samples which are adjusted for study site and income category. *p<0.05* is considered significant. Differences in MEs between distinct respiratory endotypes were tested and plotted using the Wilcoxon signed-rank test. Module membership was used to determine the interconnectedness of each metabolite to its assigned module to identify “hub” metabolites: this was defined as the correlation between each metabolite and the Module eigengenes (MEs) (strong positive values indicate high interconnectedness) as previously described^3^. Metabolite heatmaps visualized in Figures 3E, 3F, 3G, 5C, 5D, and 6B were generated using the *pheatmap* R package. To normalize metabolite abundance, Z-score scaling was applied across each group when more than two groups were present.

### Bronchial Epithelial Cell Culture and Air-Liquid Interface Differentiation

Frozen stocks of primary bronchial epithelial cells (BECs) from lung transplant donors were thawed and resuspended in PneumaCult Ex medium (STEMCELL Technologies, cat#05041). Cells were seeded into T75 CellBind flasks (Corning, cat#3290) and expanded until approximately 90% confluence, at which point they were dissociated with 0.25% trypsin-EDTA (SIGMA-Aldrich, cat# T4049-100ml) and seeded at 1 × 10⁵ cells per well onto 0.4 μm pore size Transwell inserts in 24-well plates (Costar, Corning, cat# 3460) pre-coated with 5% human placental collagen type VI (Sigma, cat# C-7521). Cells were grown to confluence in PneumaCult Ex medium supplemented with gentamicin (Sigma, concentration of 50mg/ml cat# G1397) and fluconazole (concentration of 2mg/ml UWHC, cat# 8913001). Following confluence, basal medium was replaced with PneumaCult ALI maintenance medium (STEMCELL Technologies, cat# 05002) and cultures were maintained at air-liquid interface until full differentiation, requiring approximately four weeks.

### Phosphatidylethanolamine Treatment

1-palmitoyl-2-oleoyl-sn-glycero-3-phosphoethanolamine (16:0/18:1-GPE; Cayman Chemical, cat# 20067), the hub metabolite of the UMM31 fecal phosphatidylethanolamine module identified in URECA children, was prepared in dimethyl sulfoxide (**DMSO**, Sigma-Aldrich, cat# D2650) at a stock concentration of 14.0 mM and diluted into basal culture medium to achieve a final concentration of 50 μM in the basal compartment of fully differentiated ALI cultures. Vehicle control cultures received an equivalent volume of DMSO diluted in culture medium, maintaining a constant final DMSO concentration across all conditions. Treatments were applied to the basal chamber for 24 hours prior to sample collection or viral infection.

### Rhinovirus C15 Infection

Following 24 hours of PE or vehicle treatment, cultures designated for viral challenge were inoculated apically with a clinical isolate of RV-C15^88^ (50 μL containing 1 × 10⁴ PFU equivalents). Cultures were incubated for an additional 32 hours following inoculation, corresponding to approximately two viral replication cycles. Medium was not replaced during the infection period. Experiments were performed in 24-well plates with two technical replicates per condition and three independent biological replicates.

### Sample Collection and RNA Extraction

At the end of the incubation period, 150 μL of basal supernatant was collected from each well and stored at -80°C for downstream cytokine analyses. Cells were harvested by adding 50 μL PBS (Corning, cat# 21-030-CM) to the epithelial surface and scraping for approximately 20 seconds. The recovered cell suspension was transferred into 250 μL DNA/RNA Shield (Zymo Research, cat# R1100-250) and stored at -80°C. Total RNA was purified from 100 μL of cell suspension mixed with an equal volume of RNA lysis buffer using the Quick-RNA Miniprep Kit (Zymo Research, cat# R1054) according to the manufacturer’s instructions.

### Viral RNA Quantification

To confirm successful RV-C15 infection, purified RNA was reverse transcribed using TaqMan Reverse Transcription Reagents (Life Technologies, cat# N8080234) with a virus-specific reverse primer (5’-AAACACGGACACCCAAAGTAGT-3’). Quantitative PCR was performed using Power SYBR Green PCR Master Mix (Applied Biosystems, cat# 4367659) on a QuantStudio 6 Real-Time PCR System (Thermo Fisher Scientific, cat# A43054) using forward primer 5’-CCTCCGGCCCCTGAAT-3’ and reverse primer 5’-AAACACGGACACCCAAAGTAGT-3’. Viral RNA abundance was quantified using a standard curve generated from serial 10-fold dilutions of virus with known titers ranging from 10² to 10⁷ PFU equivalents.

### Bulk RNA Sequencing

RNA purification and sequencing library preparation and sequencing were performed using Quick-RNA™ Miniprep Plus Kit (Zymo Research, cat# R1057); Illumina Stranded Total RNA Prep, Ligation with Ribo-Zero Plus (Illumina, cat# 20040529). Sequencing was performed on NovaSeq X Plus by The Center for Advanced Technology, the University of California San Francisco with 151 base paired-end reads at a target depth of 30 million reads per sample. Read quality was assessed with FastQC (v0.12.1) before and after trimming. Adapter and quality trimming were performed with fastp (v0.23.4), poly-G artifact trimming, a minimum post-trimming read length of 50 bp, and a minimum mean read quality of Phred 25. Trimmed reads were then aligned to the human reference genome (GRCh38 primary assembly) with STAR (v2.7.11b) against an index built with GENCODE release 48 annotation and a splice-junction database overhang of 146. Post-alignment quality was assessed with samtools (v1.21) flagstat and Picard (v3.3.0) CollectRnaSeqMetrics. Samples were retained if they met all three criteria: overall alignment rate >70%, median coefficient of variation of transcript coverage <1.0, and >700,000 reads assigned to genes. All 72 samples met these criteria and were retained. Gene biotype annotation was extracted from the same GENCODE v48 GTF used for alignment, and the final count matrix retained all gene biotypes. Quality metrics from all processing stages were aggregated with MultiQC (v1.9).

### Differential Gene Expression Analysis

Two technical replicates for each condition were summed, yielding four conditions with three biological replicates (12 samples). Genes with zero counts across all but one collapsed sample were excluded prior to analysis. Variance stabilizing transformation (VST) and principal component analysis (PCA) were applied to evaluate sources of transcriptional variation. Differential gene expression analysis was performed using DESeq2 (v1.52.0) in R (v1.52.0) between vehicle and 16:0/18:1-GPE and between vehicle + RV-C and 16:0/18:1-GPE + RV-C genes with a Benjamini-Hochberg adjusted p-value (p.fdr) < 0.1 were considered statistically significant.

### Pathway Enrichment Analysis

Gene Ontology Biological Process (GO-BP) enrichment analysis was performed separately on significantly upregulated and downregulated gene sets from 16:0/18:1-GPE versus vehicle comparison using Enrichr (https://maayanlab.cloud/Enrichr/). Reactome pathway enrichment analysis was performed using the Reactome Pathway Analysis tool (https://reactome.org/PathwayBrowser/#TOOL=AT) with significantly upregulated and downregulated gene lists submitted separately to identify directional pathway enrichment. Pathways with a Benjamini-Hochberg adjusted p-value < 0.1 and a minimum of 3 genes per pathway were considered significantly enriched. Results were visualized as bidirectional bar plots showing combined enrichment scores for upregulated and downregulated gene sets.

## Acknowledgements

This research was supported by the National Institute of Allergy and Infectious Diseases of the National Institutes of Health under Award Number UM1AI109565 and by Susan V. Lynch’s research program (AI128482, AI148104, UM1AI160040, and AI089473). Mustafa Özçam is supported by 1DP2AI192747 and 2T32DK007762-46. The content is solely the responsibility of the authors and does not necessarily represent the official views of the National Institutes of Health. Dr. Wheatley’s, Dr. Becker’s, and Dr. Togias’ co-authorship of this publication does not constitute endorsement by the National Institute of Allergy and Infectious Diseases, the National Institutes of Health, or any other agency of the United States government. We thank Slavena Vylkova for the internal review of this manuscript. We also thank the Immune Tolerance Network (ITN) Leadership, the IMPACT study team, and all trial participants for making this study possible, and the Childhood Asthma in Urban Settings (CAUSE) Consortium and study participants for their invaluable contributions to this research.

## Author Contributions (CRediT taxonomy)

Conceptualization: M.Ö., S.V.L., K.R.S., M.K., G.O., L.B.B. Methodology: M.Ö., D.L., S.V.L., D.J.J., M.C.A. Formal analysis: M.Ö. Investigation: M.Ö., D.L., K.M., D.T., C.S.S., C.M.V., A.C., L.M.W., C.H.B., S.S., S.M.J., P.M.B., K.R.S., M.K., G.O., R.A.W., L.B.B., A.T., D.J.J., M.C.A., J.E.G., S.V.L. Data curation: M.Ö., D.L. Visualization: M.Ö., K.M. Writing – original draft: M.Ö. Writing – review & editing: M.Ö., K.M., P.M.B., M.C.A., D.J.J., J.E.G., S.V.L. Supervision: S.V.L. Funding acquisition: M.Ö., S.V.L.

## Resource Availability

### Lead contact

Requests for further information and resources should be directed to and will be fulfilled by the lead contacts Mustafa Özçam and Susan V. Lynch.

### Materials availability

This study did not generate new unique reagents.

### Data and code availability

This paper does not report original code. The shotgun metagenomes, 16S rRNA sequencing and untargeted metabolomics data generated from the URECA cohort for this study will be deposited to the NCBI SRA, and Metabolomics Workbench^89^ databases. Th*e* untargeted metabolomics data previously generated in a study of peanut oral immunotherapy and the gut microbiome is available at the NIH Common Fund’s National Metabolomics Data Repository (NMDR) website, the Metabolomics Workbench^89^, where it has been assigned Study ID (*STOO3917*) and Project ID (*PR002450)*^90^. The data can be accessed directly via its Project DOI: (http://dx.doi.org/10.21228/M8Z84V). The RNA-sequencing data from the nasal epithelial cells have been deposited to the National Center for Biotechnology Information Gene Expression Omnibus (GEO) with accession number GSE145505 and previously reported^20^. All R scripts including 16S rRNA sequencing-data processing, Generalized Linear Mixed Models and *PERMANOVA* scripts used for data analyses and described in Methods section are available at https://github.com/lynchlab-ucsf. All R codes used to generate findings and figures in this study are available at https://github.com/ozcammustafa/URECA_gut_microbiome.git. Any additional information required to reanalyze the data reported in this paper is available from the lead contact upon request.

### Ethics Statement

Written informed consent was obtained from the families, and assent was obtained for children 7 years of age and older^6^.

## Supplementary Figures and Legends

**Supplementary Figure 1.**
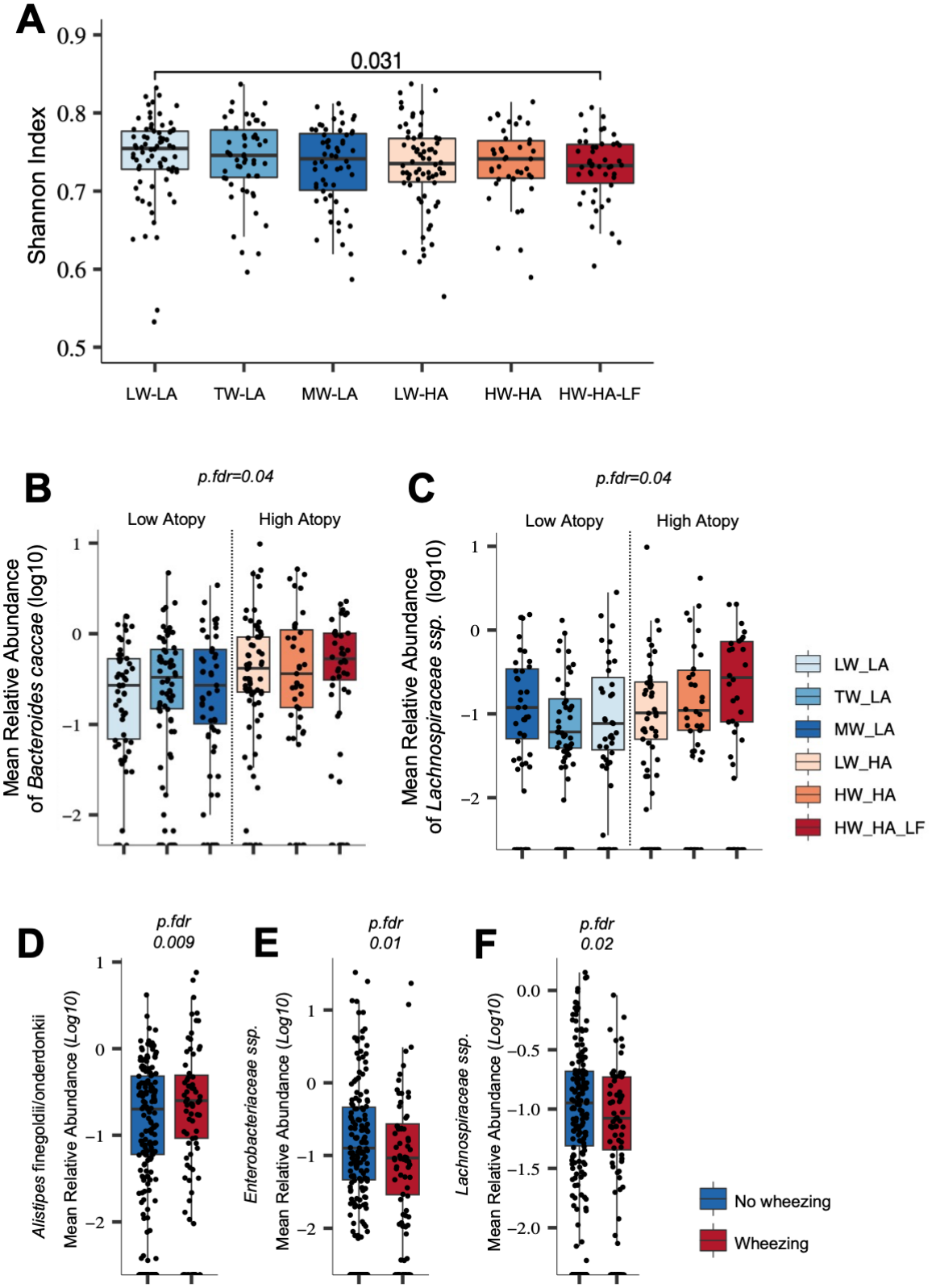
**a,** Shannon alpha diversity index is significantly lower in children with HW-HA respiratory endotypes compared with children with LW-LA respiratory endotypes (Wilcoxon test). Mean relative abundance of **b,** *Bacteroides caccae* and **c,** *Lachnospiraceae ssp.* is increased with severity of respiratory endotypes (*p.fdr=0.04*, generalized linear mixed models). **d,** children without wheezing at age 9 years had higher abundance of *Alistipes finegoldii/onderdonkii (p.fdr=0.009),* **e,** *Enterobacteriaceae ssp. (p.fdr=0.01),* **f,** and another *Lachnospiraceae ssp. (p.fdr=0.02)* compared to children without wheezing at nine years of age (generalized linear mixed models). Boxplots show the median (center line), 25th and 75th percentiles (box bounds), and whiskers extend to values within 1.5× the interquartile range.

**Supplementary Figure 2.**
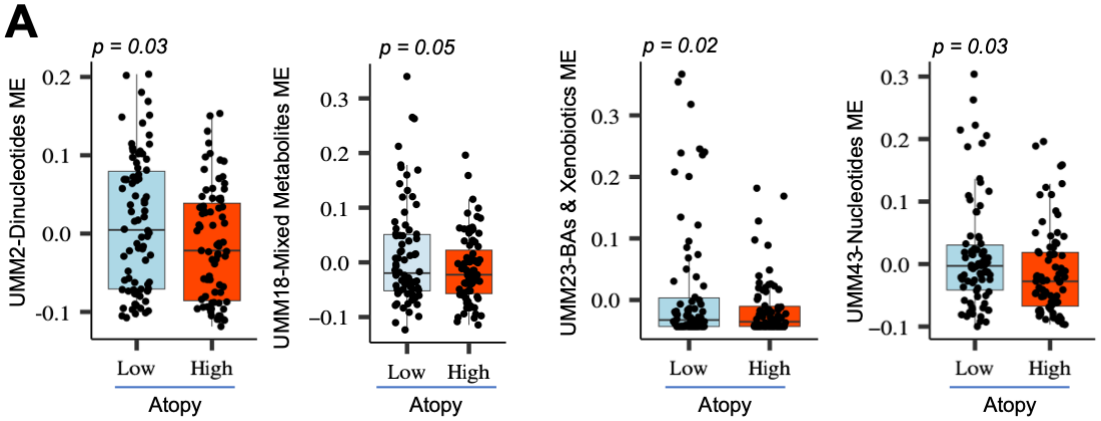
**a,** Untargeted metabolomics modules differentiated LA-associated respiratory endotypes from HA-associated respiratory endotypes. (*p<0.05, ANOVA*). AAs: Amino Acids, BAs: Bile Acids, ME: Module Eigengenes. Boxplots show the median (center line), 25th and 75th percentiles (box bounds), and whiskers extend to values within 1.5× the interquartile range.

**Supplementary Figure 3.**
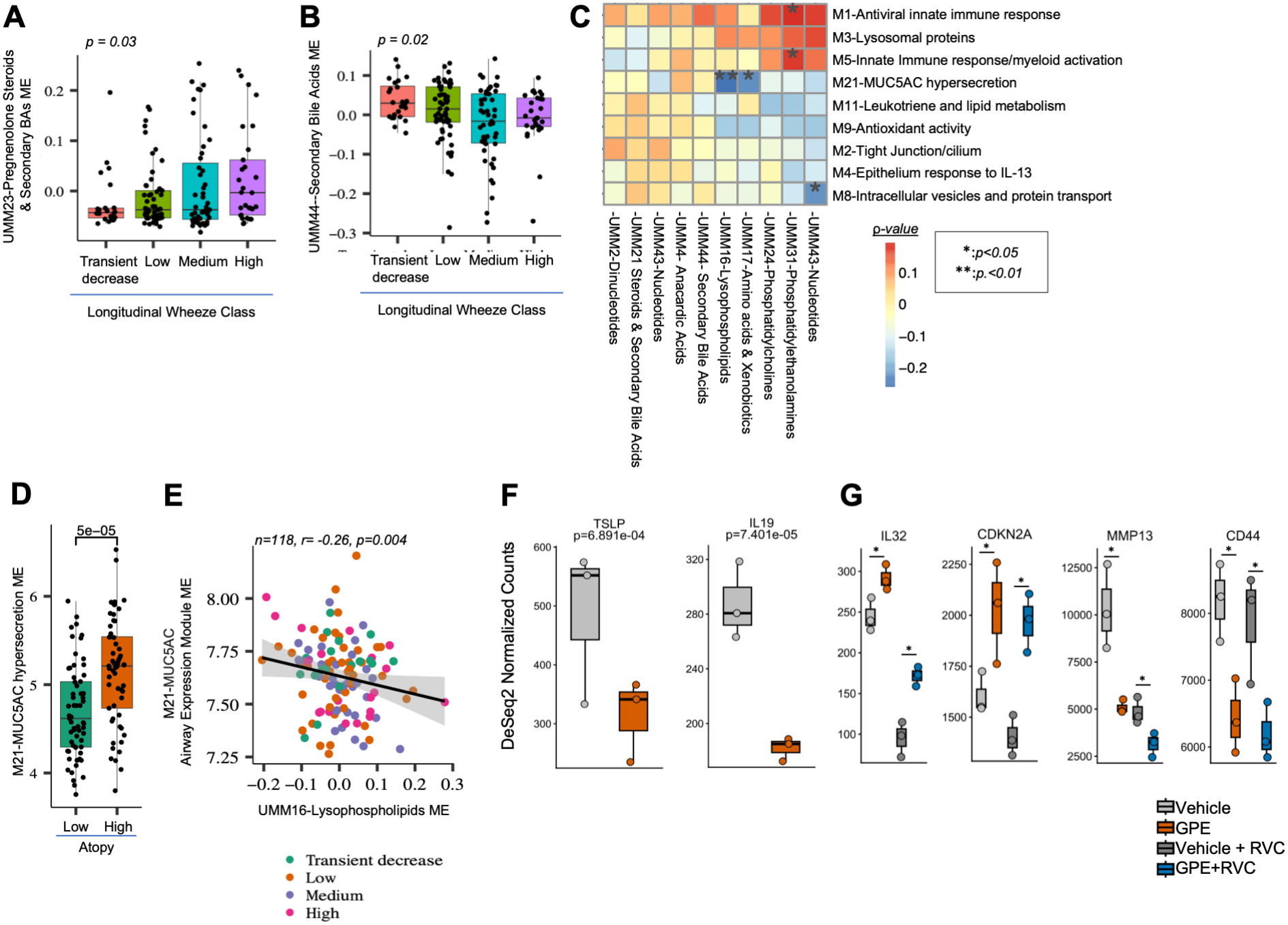
**a,** Untargeted metabolomics modules differentiated URECA children with distinct wheezing trajectories. (*p<0.05, ANOVA*). Error bars represent standard deviation. AAs: Amino Acids, BAs: Bile Acids, ME: Module Eigengenes. **b**, Correlations between nasal epithelial gene expression modules and fecal metabolite modules that were associated with atopy wheezing trajectories (*Spearman’s correlations*). **d,** Differences of the mean relative expression of the M21-*MUC5AC* hypersecretion nasal epithelial gene expression module that was associated with fecal phospholipid metabolite modules between LA versus HA-associated respiratory endotypes. Error bars represent standard deviation. **e,** The UMM16-lysophospholipids module eigengenes negatively correlate with M21-*MUC5AC* hypersecretion nasal epithelial gene expression module eigengene (*p< 0.05*, *Spearman’s correlation*). Boxplots show the median (center line), 25th and 75th percentiles (box bounds), and whiskers extend to values within 1.5× the interquartile range. **f,** DESeq2 normalized counts for IL-32, CDKN2A, MMP13, and CD44 across four conditions: Vehicle, 16:0/18:1-GPE (GPE), Vehicle + RV-C, and GPE + RV-C. Orange boxes represent GPE-treated cells, grey boxes represent vehicle-treated cells, dark grey boxes represent vehicle + RV-C-treated cells, and blue boxes represent GPE + RV-C-treated cells, demonstrating condition-specific regulation of key atopic and antiviral genes. *represents p.fdr <0.1.

## References

1 Keet, C. A. et al. Neighborhood poverty, urban residence, race/ethnicity, and asthma: Rethinking the inner-city asthma epidemic. J Allergy Clin Immun 135, 655–662 (2015). 10.1016/j.jaci.2014.11.022

2 Johnson, C. C. et al. US Childhood Asthma Incidence Rate Patterns From the ECHO Consortium to Identify High-risk Groups for Primary Prevention. Jama Pediatr 175, 919–927 (2021). 10.1001/jamapediatrics.2021.0667

3 Dave, J. M. et al. Urban-Rural Disparities in Food Insecurity and Weight Status among Children in the United States. Nutrients 16 (2024). 10.3390/nu16132132

4 Lee-Sarwar, K. A. et al. Integrative analysis of the intestinal metabolome of childhood asthma. J Allergy Clin Immunol 144, 442–454 (2019). 10.1016/j.jaci.2019.02.032

5 Özçam, M. & Lynch, S. V. The gut-airway microbiome axis in health and respiratory diseases. Nat Rev Microbiol 22, 492–506 (2024). 10.1038/s41579-024-01048-8

6 Fujimura, K. E. et al. Neonatal gut microbiota associates with childhood multisensitized atopy and T cell differentiation. Nat Med 22, 1187–1191 (2016). 10.1038/nm.4176

7 McCauley, K. E. et al. Early-life nasal microbiota dynamics relate to longitudinal respiratory phenotypes in urban children. J Allergy Clin Immunol 153, 1563–1573 (2024). 10.1016/j.jaci.2023.12.032

8 De Filippis, F. et al. Specific gut microbiome signatures and the associated pro-inflamatory functions are linked to pediatric allergy and acquisition of immune tolerance. Nat Commun 12 (2021). ARTN 5958 10.1038/s41467-021-26266-z

9 Hoskinson, C. et al. Delayed gut microbiota maturation in the first year of life is a hallmark of pediatric allergic disease. Nat Commun 14 (2023). ARTN 4785 10.1038/s41467-023-40336-4

10 Durack, J. et al. Delayed gut microbiota development in high-risk for asthma infants is temporarily modifiable by supplementation. Nat Commun 9 (2018). ARTN 707 10.1038/s41467-018-03157-4

11 Shenhav, L. et al. Microbial colonization programs are structured by breastfeeding and guide healthy respiratory development. Cell 187, 5431–5452 e5420 (2024). 10.1016/j.cell.2024.07.022

12 Cait, A. et al. Microbiome-driven allergic lung inflammation is ameliorated by short-chain fatty acids. Mucosal Immunol 11, 785–795 (2018). 10.1038/mi.2017.75

13 Trompette, A. et al. Gut microbiota metabolism of dietary fiber influences allergic airway disease and hematopoiesis. Nat Med 20, 159–166 (2014). 10.1038/nm.3444

14 Arrieta, M. C. et al. Early infancy microbial and metabolic alterations affect risk of childhood asthma. Sci Transl Med 7, 307ra152 (2015). 10.1126/scitranslmed.aab2271

15 Levan, S. R. et al. Elevated faecal 12,13-diHOME concentration in neonates at high risk for asthma is produced by gut bacteria and impedes immune tolerance. Nat Microbiol 4, 1851–1861 (2019). 10.1038/s41564-019-0498-2

16 Fujimura, K. E. et al. Neonatal gut microbiota associates with childhood multisensitized atopy and T cell differentiation. Nat Med 22, 1187–1191 (2016). 10.1038/nm.4176

17 Bae, M. et al. Akkermansia muciniphila phospholipid induces homeostatic immune responses. Nature 608, 168–173 (2022). 10.1038/s41586-022-04985-7

18 Gern, J. E. et al. The Urban Environment and Childhood Asthma (URECA) birth cohort study: design, methods, and study population. BMC Pulm Med 9, 17 (2009). 10.1186/1471-2466-9-17

19 Gern, J. E. The Urban Environment and Childhood Asthma Study. J Allergy Clin Immun 125, 545–549 (2010). 10.1016/j.jaci.2010.01.037

20 Altman, M. C. et al. Endotype of allergic asthma with airway obstruction in urban children. J Allergy Clin Immunol 148, 1198–1209 (2021). 10.1016/j.jaci.2021.02.040

21 Bacharier, L. B. et al. Longitudinal Phenotypes of Respiratory Health in a High-Risk Urban Birth Cohort. Am J Respir Crit Care Med 199, 71–82 (2019). 10.1164/rccm.201801-0190OC

22 Altman, M. C. et al. Transcriptome networks identify mechanisms of viral and nonviral asthma exacerbations in children. Nat Immunol 20, 637–651 (2019). 10.1038/s41590-019-0347-8

23 Jackson, D. J. et al. Mepolizumab for urban children with exacerbation-prone eosinophilic asthma in the USA (MUPPITS-2): a randomised, double-blind, placebo-controlled, parallel-group trial. Lancet 400, 502–511 (2022). 10.1016/S0140-6736(22)01198-9

24 Altman, M. C. et al. Inflammatory Pathways in Residual Asthma Exacerbations Among Mepolizumab-Treated Urban Children: A Secondary Analysis of a Randomized Clinical Trial. JAMA Pediatr 179, 957–970 (2025). 10.1001/jamapediatrics.2025.2044

25 Korbecki, J. & Bajdak-Rusinek, K. The effect of palmitic acid on inflammatory response in macrophages: an overview of molecular mechanisms. Inflamm Res 68, 915–932 (2019). 10.1007/s00011-019-01273-5

26 Routy, B. et al. Gut microbiome influences efficacy of PD-1-based immunotherapy against epithelial tumors. Science 359, 91–97 (2018). 10.1126/science.aan3706

27 Bjork, J. R. et al. Longitudinal gut microbiome changes in immune checkpoint blockade-treated advanced melanoma. Nat Med 30, 785–796 (2024). 10.1038/s41591-024-02803-3

28 Özçam, M. et al. Gut Symbionts R2lc and 2010 Encode a Polyketide Synthase Cluster That Activates the Mammalian Aryl Hydrocarbon Receptor. Appl Environ Microb 85 (2019). ARTN e01661-18 10.1128/AEM.01661-18

29 Agassandian, M. & Mallampalli, R. K. Surfactant phospholipid metabolism. Bba-Mol Cell Biol L 1831, 612–625 (2013). 10.1016/j.bbalip.2012.09.010

30 Ozcam, M. et al. A secondary metabolite drives intraspecies antagonism in a gut symbiont that is inhibited by cell-wall acetylation. Cell Host Microbe 30, 824–835 e826 (2022). 10.1016/j.chom.2022.03.033

31 Bernhard, W. et al. Phosphatidylcholine molecular species in lung surfactant - Composition in relation to respiratory rate and lung development. Am J Resp Cell Mol 25, 725–731 (2001). DOI 10.1165/ajrcmb.25.6.4616

32 Han, S. & Mallampalli, R. K. The Role of Surfactant in Lung Disease and Host Defense against Pulmonary Infections. Ann Am Thorac Soc 12, 765–774 (2015). 10.1513/AnnalsATS.201411-507FR

33 Hong, X. M. et al. Metabolomic profiles during early childhood and risk of food allergies and asthma in multiethnic children from a prospective birth cohort. J Allergy Clin Immun 154 (2024). 10.1016/j.jaci.2024.02.024

34 Jones, S. M. et al. Efficacy and safety of oral immunotherapy in children aged 1-3 years with peanut allergy (the Immune Tolerance Network IMPACT trial): a randomised placebo-controlled study. Lancet 399, 359–371 (2022). 10.1016/S0140-6736(21)02390-4

35 Ozcam, M. et al. Gut microbial bile and amino acid metabolism associate with peanut oral immunotherapy failure. Nat Commun 16, 6330 (2025). 10.1038/s41467-025-61161-x

36 Angelina, A. et al. The lipid interaction capacity of Sin a 2 and Ara h 1, major mustard and peanut allergens of the cupin superfamily, endorses allergenicity. Allergy 71, 1284–1294 (2016). 10.1111/all.12887

37 O’Donnell, V. B., Rossjohn, J. & Wakelam, M. J. O. Phospholipid signaling in innate immune cells. J Clin Invest 128, 2670–2679 (2018). 10.1172/Jci97944

38 Bonser, L. R. & Erle, D. J. Airway Mucus and Asthma: The Role of MUC5AC and MUC5B. J Clin Med 6 (2017). ARTN 112 10.3390/jcm6120112

39 Basnet, S. et al. Rhinovirus C causes heterogeneous infection and gene expression in airway epithelial cell subsets. Mucosal Immunol 16, 386–398 (2023). 10.1016/j.mucimm.2023.01.008

40 Love, M. I., Huber, W. & Anders, S. Moderated estimation of fold change and dispersion for RNA-seq data with DESeq2. Genome Biol 15, 550 (2014). 10.1186/s13059-014-0550-8

41 Martin-Cruz, L. et al. Tezepelumab Reverses TSLP-Driven Immunometabolic Rewiring in Human cDC2s Underlying Pathogenic Th2 and Dysfunctional Treg Responses. Allergy 81, 3695–3706 (2026). 10.1111/all.70470

42 Feleszko, W. et al. Effect of tezepelumab on asthma exacerbations co-occurring with infection-attributed acute respiratory illnesses. Ann Allergy Asthma Immunol 136, 61–65 e61 (2026). 10.1016/j.anai.2025.09.015

43 Weng, Y. H., Chen, W. Y., Lin, Y. L., Wang, J. Y. & Chang, M. S. Blocking IL-19 Signaling Ameliorates Allergen-Induced Airway Inflammation. Front Immunol 10, 968 (2019). 10.3389/fimmu.2019.00968

44 Zhou, Y. & Zhu, Y. Important Role of the IL-32 Inflammatory Network in the Host Response against Viral Infection. Viruses 7, 3116–3129 (2015). 10.3390/v7062762

45 Schmitt, T. M. et al. Dysregulated expression of the tumor suppressor p14ARF in cancer provides an effective target for TCR-T cell therapeutics. J Immunother Cancer 14 (2026). 10.1136/jitc-2025-013520

46 Nkyimbeng, T. et al. Pivotal role of matrix metalloproteinase 13 in extracellular matrix turnover in idiopathic pulmonary fibrosis. PLoS One 8, e73279 (2013). 10.1371/journal.pone.0073279

47 Vandenbroucke, R. E. et al. Matrix metalloproteinase 13 modulates intestinal epithelial barrier integrity in inflammatory diseases by activating TNF. EMBO Mol Med 5, 1000–1016 (2013). 10.1002/emmm.201202100

48 Katoh, S. Critical Involvement of CD44 in T Helper Type 2 Cell-Mediated Eosinophilic Airway Inflammation in a Mouse Model of Acute Asthma. Front Immunol 12, 811600 (2021). 10.3389/fimmu.2021.811600

49 Flores, G. et al. Urban Minority Children with Asthma: Substantial Morbidity, Compromised Quality and Access to Specialists, and the Importance of Poverty and Specialty Care. J Asthma 46, 392–398 (2009). Pii 911835500 10.1080/02770900802712971

50 Dong, T. S. & Gupta, A. Influence of Early Life, Diet, and the Environment on the Microbiome. Clin Gastroenterol Hepatol 17, 231–242 (2019). 10.1016/j.cgh.2018.08.067

51 Brown, E. M., Clardy, J. & Xavier, R. J. Gut microbiome lipid metabolism and its impact on host physiology. Cell Host Microbe 31, 173–186 (2023). 10.1016/j.chom.2023.01.009

52 Roduit, C. et al. High levels of butyrate and propionate in early life are associated with protection against atopy. Allergy 74, 799–809 (2019). 10.1111/all.13660

53 Fonseca, W. et al. supplementation attenuates respiratory viral infection via metabolic reprogramming and immune cell modulation. Mucosal Immunol 10, 1569–1580 (2017). 10.1038/mi.2017.13

54 Wirusanti, N. I., Baldridge, M. T. & Harris, V. C. Microbiota regulation of viral infections through interferon signaling. Trends Microbiol 30, 778–792 (2022). 10.1016/j.tim.2022.01.007

55 Lin, D. L. et al. 12,13-diHOME Promotes Inflammatory Macrophages and Epigenetically Modifies Their Capacity to Respond to Microbes and Allergens. J Immunol Res 2024, 2506586 (2024). 10.1155/2024/2506586

56 Zhang, X. S. et al. Gut microbiota phospholipids regulate intestinal gene expression and can counteract the effects of antibiotic treatment. bioRxiv (2025). 10.1101/2025.01.28.633906

57 Hurley, B. P. & McCormick, B. A. Multiple roles of phospholipase A2 during lung infection and inflammation. Infect Immun 76, 2259–2272 (2008). 10.1128/IAI.00059-08

58 Lisitsa, A., Klimanov, I., Soodaeva, S., Averyanov, A. & Kuzovlev, O. The evaluation of the efficacy and safety of phospholipids’ inhalation in patients with bronchial asthma (BA): A prospective randomized placebo-controlled study. Eur Respir J 40 (2012).

59 Numata, M. & Voelker, D. R. Anti-inflammatory and anti-viral actions of anionic pulmonary surfactant phospholipids. Biochim Biophys Acta Mol Cell Biol Lipids 1867, 159139 (2022). 10.1016/j.bbalip.2022.159139

60 Sohlenkamp, C. & Geiger, O. Bacterial membrane lipids: diversity in structures and pathways. Fems Microbiol Rev 40, 133–159 (2016). 10.1093/femsre/fuv008

61 Ansaldo, E. et al. induces intestinal adaptive immune responses during homeostasis. Science 364, 1179-+ (2019). 10.1126/science.aaw7479

62 Routy, B. et al. Gut microbiome influences efficacy of PD-1-based immunotherapy against epithelial tumors. Science 359, 91-+ (2018). 10.1126/science.aan3706

63 Altman, M. C. et al. Transcriptome networks identify mechanisms of viral and nonviral asthma exacerbations in children. Nat Immunol 20, 637-+ (2019). 10.1038/s41590-019-0347-8

64 Seco-Hidalgo, V. et al. Rurality and relative poverty drive acquisition of a stable and diverse gut microbiome in early childhood in a non-industrialized setting. Sci Rep-Uk 15 (2025). ARTN 5601 10.1038/s41598-025-89224-5

65 Zuniga-Chaves, I. et al. Neighborhood socioeconomic status is associated with low diversity gut microbiomes and multi-drug resistant microorganism colonization. Npj Biofilms Microbi 9 (2023). ARTN 61 10.1038/s41522-023-00430-3

66 Lee-Sarwar, K. A. et al. Integrative analysis of the intestinal metabolome of childhood asthma. J Allergy Clin Immun 144, 442–454 (2019). 10.1016/j.jaci.2019.02.032

67 Kicic, A. et al. Assessing the unified airway hypothesis in children via transcriptional profiling of the airway epithelium. J Allergy Clin Immun 145, 1562–1573 (2020). 10.1016/j.jaci.2020.02.018

68 Lopez-Guisa, J. M. et al. Airway epithelial cells from asthmatic children differentially express proremodeling factors. J Allergy Clin Immun 129, 990–U496 (2012). 10.1016/j.jaci.2011.11.035

69 Poole, A. et al. Dissecting childhood asthma with nasal transcriptomics distinguishes subphenotypes of disease. J Allergy Clin Immun 133, 670-+ (2014). 10.1016/j.jaci.2013.11.025

70 Afshan, T. S. et al. Research protocol and recruitment redesign of a study of pregnant women and their infants during the COVID-19 pandemic: Childhood Allergy and the NeOnatal Environment (CANOE). J Allergy Clin Immunol Glob 3, 100270 (2024). 10.1016/j.jacig.2024.100270

71 Keet, C. et al. The SunBEAm birth cohort: Protocol design. J Allergy Clin Immunol Glob 2 (2023). 10.1016/j.jacig.2023.100124

72 DeAngelis, K. M. et al. Selective progressive response of soil microbial community to wild oat roots. Isme J 3, 168–178 (2009). 10.1038/ismej.2008.103

73 Caporaso, J. G. et al. Global patterns of 16S rRNA diversity at a depth of millions of sequences per sample. P Natl Acad Sci USA 108, 4516–4522 (2011). 10.1073/pnas.1000080107

74 McCauley, K. E. et al. Heritable vaginal bacteria influence immune tolerance and relate to early-life markers of allergic sensitization in infancy. Cell Rep Med 3 (2022). ARTN 100713 10.1016/j.xcrm.2022.100713

75 Kuczynski, J. et al. Using QIIME to analyze 16S rRNA gene sequences from microbial communities. Curr Protoc Microbiol **Chapter** 1, Unit 1E 5 (2012). 10.1002/9780471729259.mc01e05s27

76 Callahan, B. J. et al. DADA2: High-resolution sample inference from Illumina amplicon data. Nat Methods 13, 581–583 (2016). 10.1038/nmeth.3869

77 Quast, C. et al. The SILVA ribosomal RNA gene database project: improved data processing and web-based tools. Nucleic Acids Res 41, D590–596 (2013). 10.1093/nar/gks1219

78 Schliep, K. P. phangorn: phylogenetic analysis in R. Bioinformatics 27, 592–593 (2011). 10.1093/bioinformatics/btq706

79 Schliep, K., Potts, A. J., Morrison, D. A. & Grimm, G. W. Intertwining phylogenetic trees and networks. Methods Ecol Evol 8, 1212–1220 (2017). 10.1111/2041-210x.12760

80 Wright, E. S. Using DECIPHER v2.0 to Analyze Big Biological Sequence Data in R. R J 8, 352–359 (2016).

81 Davis, M. P. A., van Dongen, S., Abreu-Goodger, C., Bartonicek, N. & Enright, A. J. Kraken: A set of tools for quality control and analysis Of high-throughput sequence data. Methods 63, 41–49 (2013). 10.1016/j.ymeth.2013.06.027

82 Schneider, V. A. et al. Evaluation of GRCh38 and de novo haploid genome assemblies demonstrates the enduring quality of the reference assembly. Genome Res 27, 849–864 (2017). 10.1101/gr.213611.116

83 Beghini, F. et al. Integrating taxonomic, functional, and strain-level profiling of diverse microbial communities with bioBakery 3. Elife 10 (2021). ARTN e65088 10.7554/eLife.65088

84 McMurdie, P. J. & Holmes, S. phyloseq: An R Package for Reproducible Interactive Analysis and Graphics of Microbiome Census Data. Plos One 8 (2013). ARTN e61217 10.1371/journal.pone.0061217

85 Paradis, E. & Schliep, K. ape 5.0: an environment for modern phylogenetics and evolutionary analyses in R. Bioinformatics 35, 526–528 (2019). 10.1093/bioinformatics/bty633

86 Dixon, P. VEGAN, a package of R functions for community ecology. J Veg Sci 14, 927–930 (2003). 10.1658/1100-9233(2003)014[0927:Vaporf]2.0.Co;2

87 Langfelder, P. & Horvath, S. WGCNA: an R package for weighted correlation network analysis. BMC Bioinformatics 9, 559 (2008). 10.1186/1471-2105-9-559

88 Bochkov, Y. A. et al. Molecular modeling, organ culture and reverse genetics for a newly identified human rhinovirus C. Nat Med 17, 627–632 (2011). 10.1038/nm.2358

89 Sud, M. et al. Metabolomics Workbench: An international repository for metabolomics data and metadata, metabolite standards, protocols, tutorials and training, and analysis tools. Nucleic Acids Res 44, D463–470 (2016). 10.1093/nar/gkv1042

90 Ozcam, M. Gut Microbial Bile and Amino Acid Metabolism Associate with Peanut Oral Immunotherapy Failure Metabolomics Data. (2025). 10.21228/M8Z84V

